# Microglial lipid droplet accumulation mediated by ACSL1 is DRP1-dependent

**DOI:** 10.64898/2026.12.16.774200

**Authors:** Said S. Salehe, Rebecca Z. Fan, Harry J. Brown, Yan Jin, Quentin Felty, Haiwei Gu, Yanhao Lai, Kim Tieu

## Abstract

Lipid droplet (LD) accumulation is increasingly associated with aging and neurodegenerative disease, but the upstream mechanisms linking inflammatory signaling to LD biogenesis remain incompletely defined. Here, we identify dynamin-related protein 1 (DRP1) as a regulator of LD accumulation through transcriptional control of long-chain acyl-CoA synthetase 1 (ACSL1). Untargeted lipidomics revealed that partial *Dnm1l* (encoding DRP1) deletion attenuated age-associated accumulation of triglyceride and phosphatidylglycerol species in the ventral midbrain. Across animal models of aging, lipopolysaccharide (LPS)-induced inflammation, and α-synuclein overexpression, LDs accumulated most prominently in microglia, with lower burdens in dopaminergic neurons and astrocytes. Microglial DRP1 abundance correlated positively with LD burden, whereas genetic or pharmacological DRP1 inhibition reduced LD accumulation and inflammatory gene expression. Mechanistically, DRP1 reduction suppressed *Rela* and *Acsl1* expression, while inhibition of NF-κB or ACSL activity similarly decreased LD accumulation. Analysis of single-nucleus RNA-sequencing data from human substantia nigra revealed increased ACSL1 expression in Parkinson’s disease (PD) microglia and dopaminergic neurons and increased PLIN2 expression in PD microglia. Microglia and dopaminergic neurons with high LD-associated transcriptional scores showed enrichment of inflammatory pathways, including TNF-α signaling through NF-κB, interferon-γ response, and IL-6–JAK–STAT3 signaling. Independent postmortem analyses confirmed increased ACSL1 and PLIN2 transcripts, perilipin-2 protein, and microglial and neuronal LD burden in PD tissue. In α-synuclein-overexpressing mice, partial *Dnm1l* deletion attenuated *Acsl1* induction and LD accumulation. Together, these findings support a DRP1–NF-κB–ACSL1 pathway linking inflammatory transcriptional signaling to LD accumulation and identify DRP1 as an upstream regulator of lipid remodeling and neuroinflammation in aging and PD.

## Introduction

Microglia are the resident innate immune cells of the central nervous system and continuously survey the neural environment while supporting tissue maintenance, synaptic remodeling, and immune defense [1]. Injury, infection, and damage-associated molecular patterns (DAMPs) induce coordinated morphological, metabolic, transcriptional, and functional changes [2]. These responses span a continuum of morphological and functional states, including ramified (surveillance), hyper-ramified (priming), deramified (activation), hypertrophic or bushy (signaling and containment), amoeboid (phagocytosis), dystrophic (senescence), and rod-shaped phenotypes with potential neuroprotective functions [3–5]. Single-cell studies have further refined this framework by identifying diverse, context-dependent transcriptional states, including disease-associated microglia, and by resolving dynamic activation trajectories that challenge the traditional binary M1/M2 classification [6–10].

Metabolic reprogramming is integral to these state transitions. Inflammatory stimulation shifts microglial energy production toward glycolysis and remodels lipid metabolism to support cytokine synthesis, phagocytosis, and immune signaling [11–14]. When activation persists, however, this adaptation can become maladaptive and contribute to chronic inflammation, oxidative stress, and impaired cellular homeostasis [15]. Lipid droplets (LDs), organelles that store triacylglycerols and sterol esters, are prominent in dysfunctional microglia in aging and neurodegeneration [16–18]. Lipid-droplet-accumulating microglia (LDAM) exhibit impaired phagocytosis, increased reactive oxygen species, and enhanced production of pro-inflammatory mediators [17]. The molecular events that initiate and sustain this phenotype remain incompletely defined.

LD biogenesis depends on activation of free fatty acids to fatty acyl-CoAs by long-chain acyl-CoA synthetases (ACSLs), followed by their incorporation into neutral lipids [19, 20]. Among the five mammalian ACSL isoforms, ACSL1, ACSL3, and ACSL4 have been linked to lipid storage, whereas ACSL5 and ACSL6 preferentially support fatty-acid oxidation and membrane lipid remodeling, respectively [21–25]. ACSL1 has emerged as an important mediator of pathological lipid-droplet accumulation in inflammatory microglia [21, 26]. By converting long-chain fatty acids to fatty acyl-CoAs, ACSL1 channels fatty acids into neutral-lipid synthesis, thereby supporting LD biogenesis and the metabolic requirements of activated microglia. Consistent with this function, ACSL1 expression increases following LPS exposure, whereas genetic or pharmacological suppression of *Acsl1* reduces LD accumulation, microglial activation, and pro-inflammatory cytokine production [21, 26–28]. Increased ACSL1 expression has also been associated with LD-rich microglial states in aging, Alzheimer’s disease (AD), and Parkinson’s disease (PD), implicating ACSL1 in the lipid remodeling associated with aging and neurodegeneration [17, 26, 29].

Inflammatory signaling and lipid remodeling converge at NF-κB. NF-κB/p65 binds the *Acsl1* promoter and increases its transcription in macrophages, providing a direct mechanism through which inflammatory stimuli can redirect fatty acids toward lipid storage [30]. Thus, ACSL1-dependent LD formation may constitute an integral component of the inflammatory program rather than merely a passive consequence of cellular stress. Together, these findings position ACSL1 as a mechanistic link between inflammatory transcription and the metabolic reprogramming that sustains activated microglial states.

We recently identified an extramitochondrial function of DRP1 in neuroinflammation. Following inflammatory stimulation, DRP1 accumulates in the nucleus, binds to the *Rela* promoter, and increases NF-κB-dependent transcription[31]. Because NF-κB regulates *Acsl1*, we hypothesized that DRP1 acts upstream of LD biogenesis through a DRP1-NF-κB-ACSL1 pathway. We tested this hypothesis in primary microglia, aging and LPS-treated mice, α-synuclein-overexpressing mice, and human PD tissue. We report here that reducing DRP1 genetically or pharmacologically suppresses *Acsl1* induction, LD accumulation, and inflammatory signaling. These findings define a previously unrecognized link between DRP1-dependent transcription and lipid metabolic reprogramming and provide a mechanistic framework for LD accumulation in aging and PD.

## Results

### Partial DRP1 Deficiency Attenuates Age-Associated Triglyceride Accumulation and Brain Lipidomic Remodeling

Aging alters brain metabolism and lipid homeostasis [32–34]. Given that DRP1 regulates neuroinflammation [31] and that triglyceride metabolism contributes to inflammatory microglial states [28], we asked whether DRP1 drives age-related metabolic and lipidomic remodeling. We performed untargeted metabolomic and lipidomic profiling of ventral midbrain tissue—the region that contains dopaminergic neurons—from young (3-4 months) and aged (18-24 months) wild-type (*Dnm1l*⁺^/^⁺) and heterozygous DRP1-deficient (*Dnm1l*⁺^/^⁻) mice (Fig. 1A). Heterozygous mice were used because complete *Dnm1l* deletion is embryonically lethal; this model has been extensively characterized in our previous studies [31, 35].

**Fig. 1.**
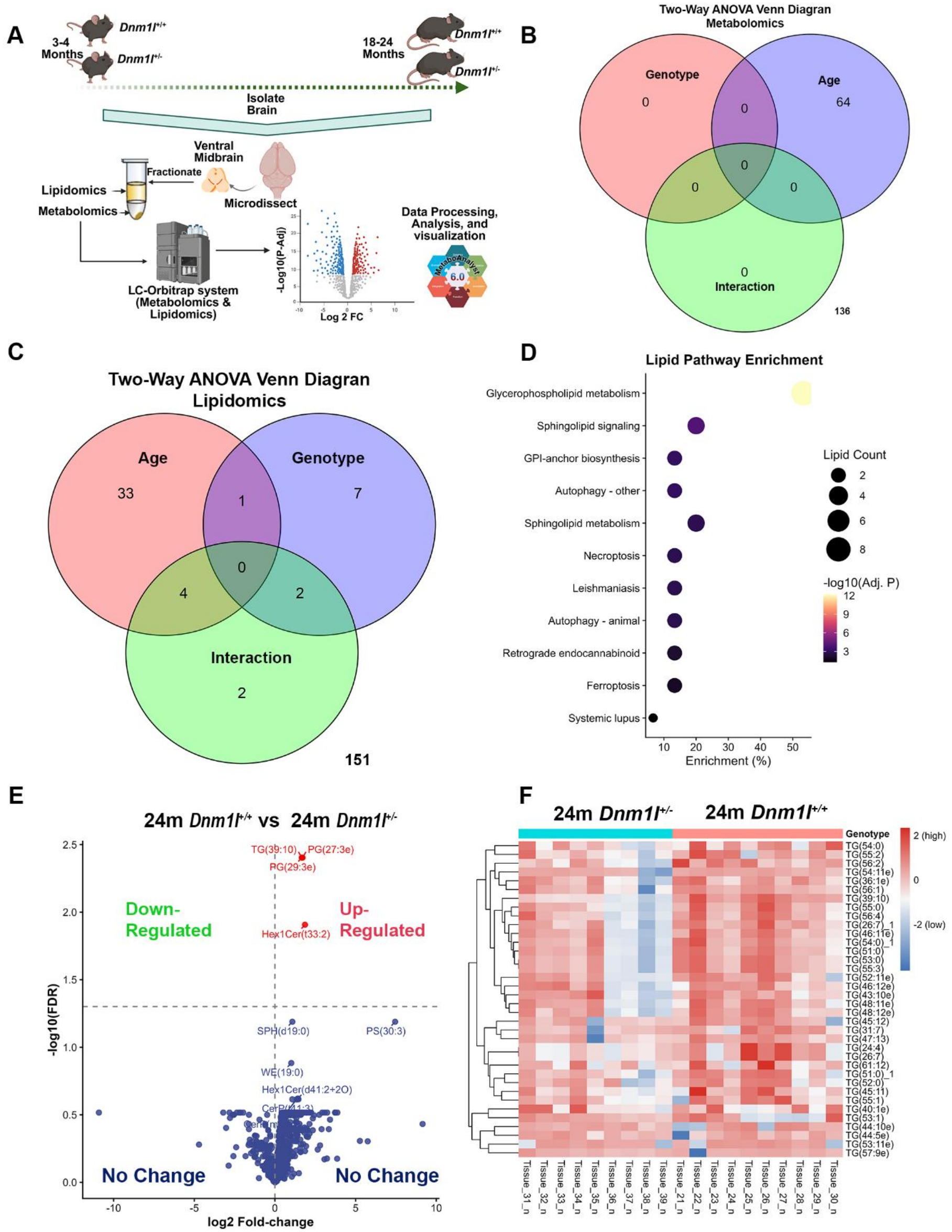
Partial DRP1 deficiency attenuates age-associated triglyceride accumulation and brain lipidomic remodeling. **(A)** Experimental design. Young (3-4 months) and aged (18-24 months) wild-type (*Dnm1l*⁺/⁺) and heterozygous DRP1-deficient (*Dnm1l*⁺/⁻) mice underwent untargeted metabolomic and lipidomic profiling. Each age and genotype group included 10 mice (5 females and 5 males). Brain tissue was collected for metabolomic, lipidomic, and pathway-enrichment analyses. **(B)** Venn diagram showing metabolites significantly affected by age, genotype, or their interaction in a two-way ANOVA. Among 1,102 detected metabolites, age was the principal source of variation, whereas partial DRP1 deficiency produced minimal effects on the global metabolome (n=10 mice per group; 5 females and 5 males). **(C)** Venn diagram showing lipid species significantly affected by age, genotype, or their interaction in a two-way ANOVA. Among 853 detected lipid species, the analysis identified genotype-dependent and age-by-genotype interaction effects (n=9-10 mice per group; 4-5 females and 4-5 males). **(D)** Pathway overrepresentation analysis of significantly altered lipid species. Bubble size represents the number of identified lipids assigned to each pathway, and color intensity represents significance based on Bonferroni-adjusted *P* values. **(E)** Volcano plot comparing lipid profiles in aged *Dnm1l*⁺/⁺ and *Dnm1l*⁺/⁻ mice. The x-axis shows log_2_ fold change and the y-axis shows -log_10_(FDR). Red and green points indicate lipid species significantly increased or decreased, respectively, in *Dnm1l*⁺/⁺ relative to *Dnm1l*⁺/⁻ mice (FDR<0.05; n=9-10 mice per group; 4-5 females and 4-5 males). **(F)** Heatmap showing the relative abundance of triglyceride species in aged *Dnm1l*⁺/⁺ and *Dnm1l*⁺/⁻ mice. The broad triglyceride accumulation observed in aged *Dnm1l*⁺/⁺ mice was attenuated by partial DRP1 deficiency (n=9-10 mice per group; 4-5 females and 4-5 males). Data were analyzed by two-way ANOVA with age and genotype as factors. Because no significant sex effects were detected, data from males and females were combined for subsequent analyses.

Untargeted metabolomics identified 1,102 metabolites (Supplementary data 1). Two-way ANOVA with age and genotype as factors identified 64 metabolites affected by age, whereas partial DRP1 deficiency produced no significant global metabolomic effect at either age (Fig. 1B; Supplementary Table 1). Age-associated metabolites were enriched in phenylalanine, tyrosine, and tryptophan biosynthesis; glutathione metabolism; and ubiquinone biosynthesis (Supplementary Fig. 1), pathways previously linked to brain aging [36]. In contrast to the metabolomics data, lipidomics profiling revealed a more pronounced influence of DRP1 on age-related lipid remodeling. Untargeted lipidomic profiling of the nonpolar fraction identified 853 lipid species (Supplementary Data 2). Age significantly affected 38 species, including 33 with an age main effect independent of genotype or interaction (Fig. 1C). Genotype affected 10 species, seven of which affected by DRP1 genotype, without significant age or interaction effects. Notably, eight species showed a significant age-by-genotype interaction, indicating that partial DRP1 deficiency altered their age-dependent trajectories. Of these, four showed age effects and age x genotype interactions, two showed genotype effects and age x genotype interactions, two showed an interaction without either main effect of age or genotype, one was significantly altered by both age and genotype independently. No species was significant for all three terms (Supplementary Table 2). Together, this Venn diagram indicates that first, aging is the predominant factor influencing the lipidome. Second, DRP1 genotype independently influences lipid abundance. Third, eight lipids show significant age x genotype interactions - indicating that the effects of aging on these lipids were dependent on DRP1 genotype

To better understand the biological processes affected by these lipid alterations, we performed pathway overrepresentation analysis. This analysis identified glycerophospholipid metabolism, sphingolipid metabolism, and sphingolipid signaling among the enriched pathways (Fig. 1D). We then compared aged *Dnm1l*⁺^/^⁺ and *Dnm1l*⁺^/^⁻ mice because several species showed age-by-genotype interactions. Aged wild-type mice were enriched in multiple triglyceride (TG) and phosphatidylglycerol (PG) species relative to age-matched *Dnm1l*⁺^/^⁻ littermates (Fig. 1E). Heatmap analysis showed broad TG accumulation in aged *Dnm1l*⁺^/^⁺ mice that was substantially attenuated by partial DRP1 deficiency (Fig. 1F); PG species showed a similar pattern (Supplementary Fig. 2). For all analyses, male and female mice were combined as no sex-specific differences were observed.

In combination, these results show that aging broadly remodels the brain lipidome and that partial DRP1 deficiency selectively modifies this response, particularly the accumulation of TG and PG species. The absence of a comparable global metabolomic effect argues against nonspecific suppression of brain metabolism and instead supports a more selective influence of DRP1 on age-associated lipid homeostasis.

### Partial DRP1 Deficiency Reduces Age-Associated Lipid-Droplet Accumulation in the Brain

Age-associated lipid remodeling increases fatty acids and bioactive lipids that can supply LD biogenesis [18, 37, 38]. We therefore asked whether the lipidomic differences between aged *Dnm1l*⁺^/^⁺ and *Dnm1l*⁺^/^⁻ mice were accompanied by altered cellular LD burden. Substantia nigra sections from young and aged *Dnm1l*⁺^/^⁺ and *Dnm1l*⁺^/^⁻ mice were immunostained for the LD marker perilipin-2 together with markers of microglia, astrocytes, or dopaminergic (DA) neurons. Confocal microscopy and three-dimensional Imaris reconstruction were used to quantify perilipin-2 -positive structures within each cell population. Aging increased LD abundance in microglia and DA neurons of *Dnm1l*⁺^/^⁺ mice (Fig. 2A-C). Both increases were attenuated in age-matched *Dnm1l*⁺^/^⁻ mice. Astrocytes contained comparatively few LDs and showed only modest age-associated changes (Supplementary Fig. 3).

**Fig. 2.**
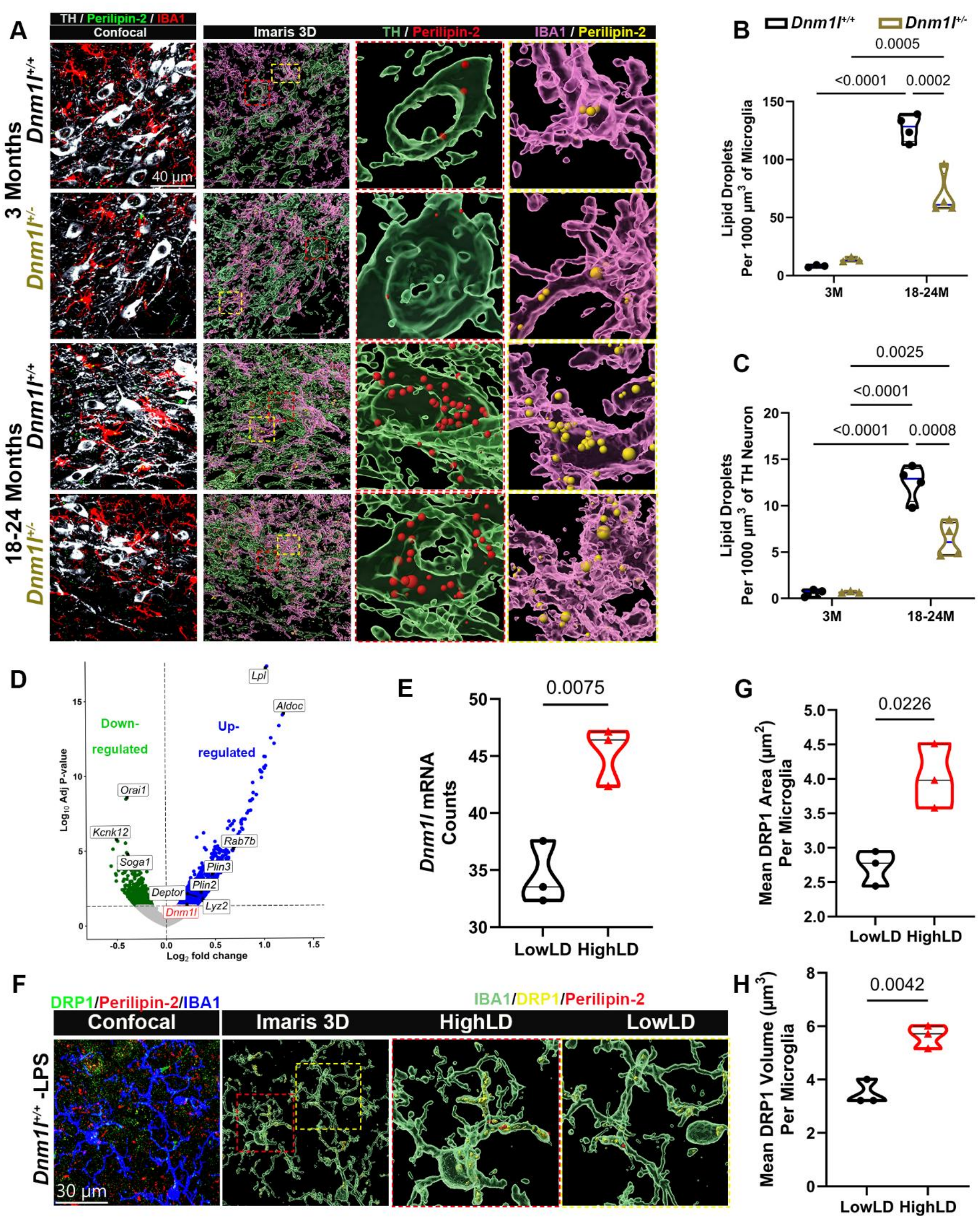
DRP1 Deficiency attenuates age-associated lipid droplet accumulation in microglia and DA neurons. **(A)** Representative confocal and Imaris 3-D redering images of substantia nigra section immunostained for the lipid droplet marker (perilipin-2) in microglia (IBA11) and DA neurons (TH) in young and aged *Dnm1l^+/+^* and *Dnm1l^+/-^* mice. (**B-C**) Quantification of lipid droplet abundance in microglia (**B**) and DA neurons (**C**). Three-dimensional surface reconstruction and volumetric analysis were performed using Imaris software. Lipid droplets associated with individual IBA1^+^ microglia or TH^+^ neurons were quantified and normalized to cell volume. Normalized lipid droplet counts were averaged across technical replicates to generate a single value for each animal (young: n = 3 mice per genotype; aged: n = 4 mice per genotype). (D) Volcano plot of RNA-Seq of microglia LD flow-sorted into high LD and low LD from LPS-treated mice, showing significantly upregulated and downregulated genes in LD high versus LD low microglia. The red box highlights the upregulation of the *Dnm1l* gene transcript in microglia with high LD (n=3 per group). **(E)** A violin plot showing the normalized *Dnm1l* transcripts between microglia from LPS-injected mice, flow-sorted into high lipid droplets (HighLD) and low lipid droplets (LowLD) (n=3 per group). (F) immunofluorescence of perilipin-2 (Red) and DRP1 (Green) in microglia from LPS-injected mice (1mg/kg/day for 4 days). After 3D rendering of microglia structure, DRP1 signal, and perilipin-2 signal using Imaris, microglia were classified as high (>75% perilipin-2) or low (< 25% perilipin-2) lipid droplets using the perilipin-2 signal. Then, the average area and volume occupied by DRP1 in each microglia were quantified. (**G-H**) Quantification of the area and volume occupied by DRP1 in microglia, segmented into high lipid droplets (HighLD) and low lipid droplets (LowLD), n=3 per group. Data are presented as mean ± SEM. Statistical analyses were performed using two-way ANOVA with age and genotype as factors, and a t-test for two-group comparison followed by Tukey’s multiple-comparison test.

Microglia contained approximately three- to four-fold more LDs than DA neurons (Supplementary Fig. 3), identifying them as the predominant LD-containing population examined in the aged substantia nigra. The reduced lipid droplet abundance in aged *Dnm1l^+/-^* mice prompted us to ask whether DRP1 abundance correlates with microglial LD burden. Reanalysis of RNA-seq data from BODIPY-sorted microglia isolated after LPS treatment (GSE139946) showed higher *Dnm1l* expression in LD-high than LD-low microglia (Fig. 2D-E; p<0.001)[17]. To validate these results, we injected 3-month-old *Dnm1l^+/+^* mice with the same LPS regimen used in the study above [17]. By combining immunofluorescence staining and Imaris 3D rendering using our independent LPS cohort, perilipin-2-based classification similarly showed greater DRP1 area and volume in LD-high microglia than in LD-low microglia (Fig. 2F-H; p<0.05). Although these associations do not establish directionality, together with the genetic data they support a model in which DRP1 contributes to age-associated LD accumulation.

### Partial DRP1 Deficiency Attenuates LPS-induced Lipid-Droplet Accumulation

We next tested whether the protection observed during aging extended to an acute inflammatory model. Three-month-old *Dnm1l*⁺^/^⁺ and *Dnm1l*⁺^/^⁻ mice received LPS using the regimen previously used to induce LD accumulation in adult mice[17], and ventral midbrain tissue was analyzed 24 hours after the final injection (Fig. 3A). LPS produced the greatest LD increase in microglia, followed by DA neurons; astrocytes showed no significant increase (Supplementary Fig. 4). Partial DRP1 deficiency significantly reduced LPS-induced LD accumulation in microglia and DA neurons (Fig. 3B-D). Thus, the effect of DRP1 reduction is reproduced across chronic aging and acute inflammatory stress, with the strongest phenotype in microglia.

**Fig. 3.**
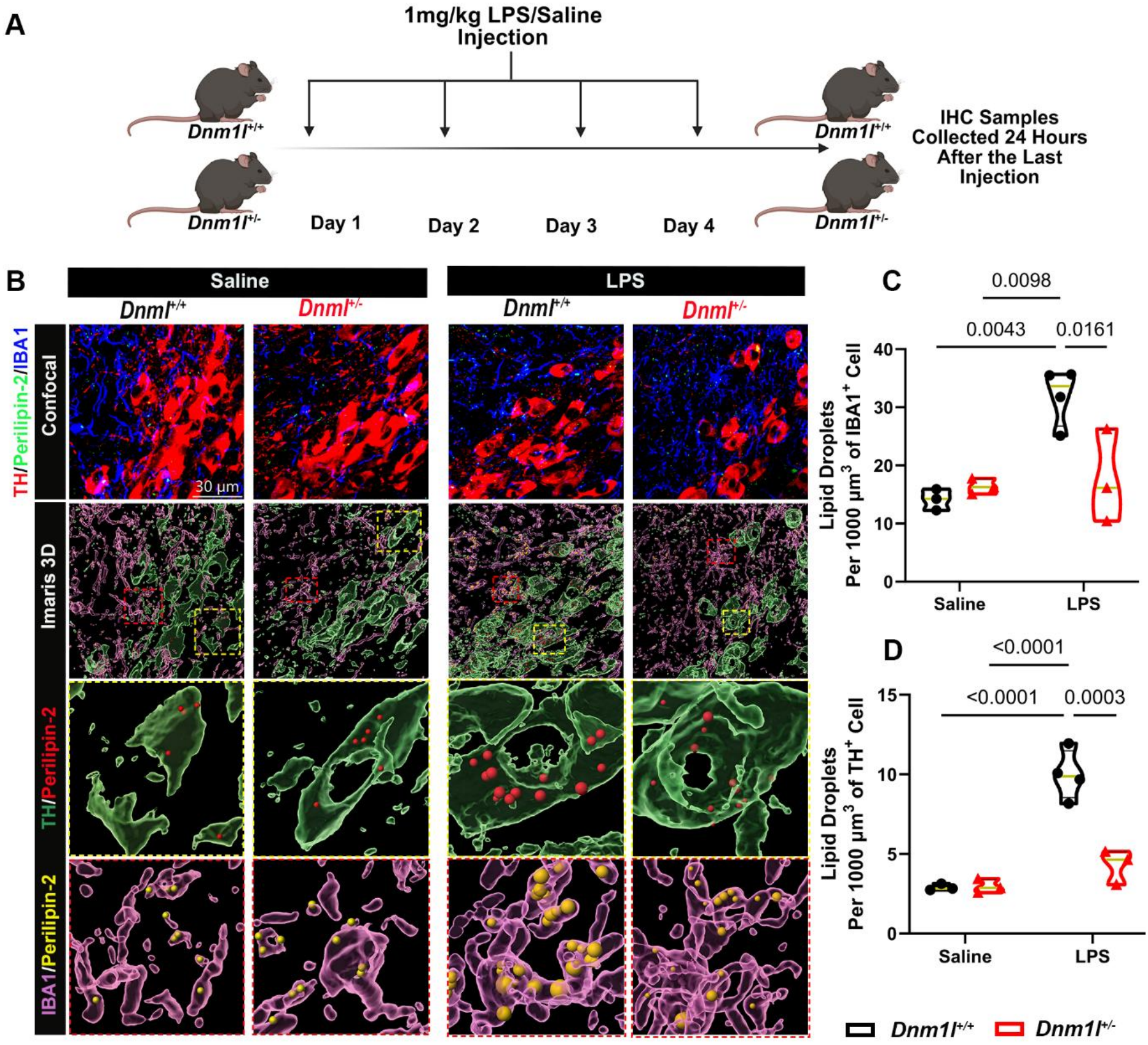
Partial DRP1 Knockout Attenuates LPS-induced Lipid Droplet Accumulation in Microglia. **(A)** Schematic diagram of 3-month-old *Dnm1l^+/+^* and *Dnm1l^+/-^* mice injected with LPS (1mg/kg per day) for 4 days, and samples were used for immunofluorescence staining. **(B)** Coronal brain sections from three-four animals (3 technical replicates per animal) from LPS and Saline injected *Dnm1l^+/+^* and *Dnm1l^+/-^* were stained for lipid droplets. Representative confocal and Imaris images immunostained for lipid droplets (perilipin-2) in microglia (IBA1) and DA neurons (TH). **(C-D)** Quantification of the number of lipid droplets per volume of cell for microglia and DA neurons (n=3-4 mice per group, 15-20 images per section). Data were analyzed using two-way ANOVA followed by Tukey’s post hoc test for multiple comparisons.

### DRP1 Regulates Lipid-Droplet Accumulation Through *Acsl1*

To identify the lipid-metabolic pathway downstream of DRP1, we examined ACSL family members. ACSL enzymes convert free long-chain fatty acids to fatty acyl-CoAs, thereby committing them to downstream pathways that include neutral-lipid synthesis [39]. ACSL1, ACSL3, and ACSL4 have each been implicated in LD formation or lipid storage [21–23], whereas ACSL5 and ACSL6 preferentially support fatty-acid oxidation and membrane incorporation of polyunsaturated fatty acids, respectively [24, 25].

In RNA-seq data from primary mouse microglia treated with LPS for 24 hours (GSE254217) [40], LPS increased *Acsl1* and *Acsl4* expression (both p<0.001) and decreased *Acsl3* expression (p=0.019; Fig. 4A-C). *Acsl1* showed the largest change. In primary microglia, the DRP1 inhibitor P110 attenuated LPS-induced *Acsl1* expression (p=0.0002) without significantly altering the LPS responses of *Acsl3* or *Acsl4* (Fig. 4D-F). This selectivity at the transcript level indicates ACSL1 as the principal ACSL isoform associated with the DRP1-dependent response.

**Fig.4.**
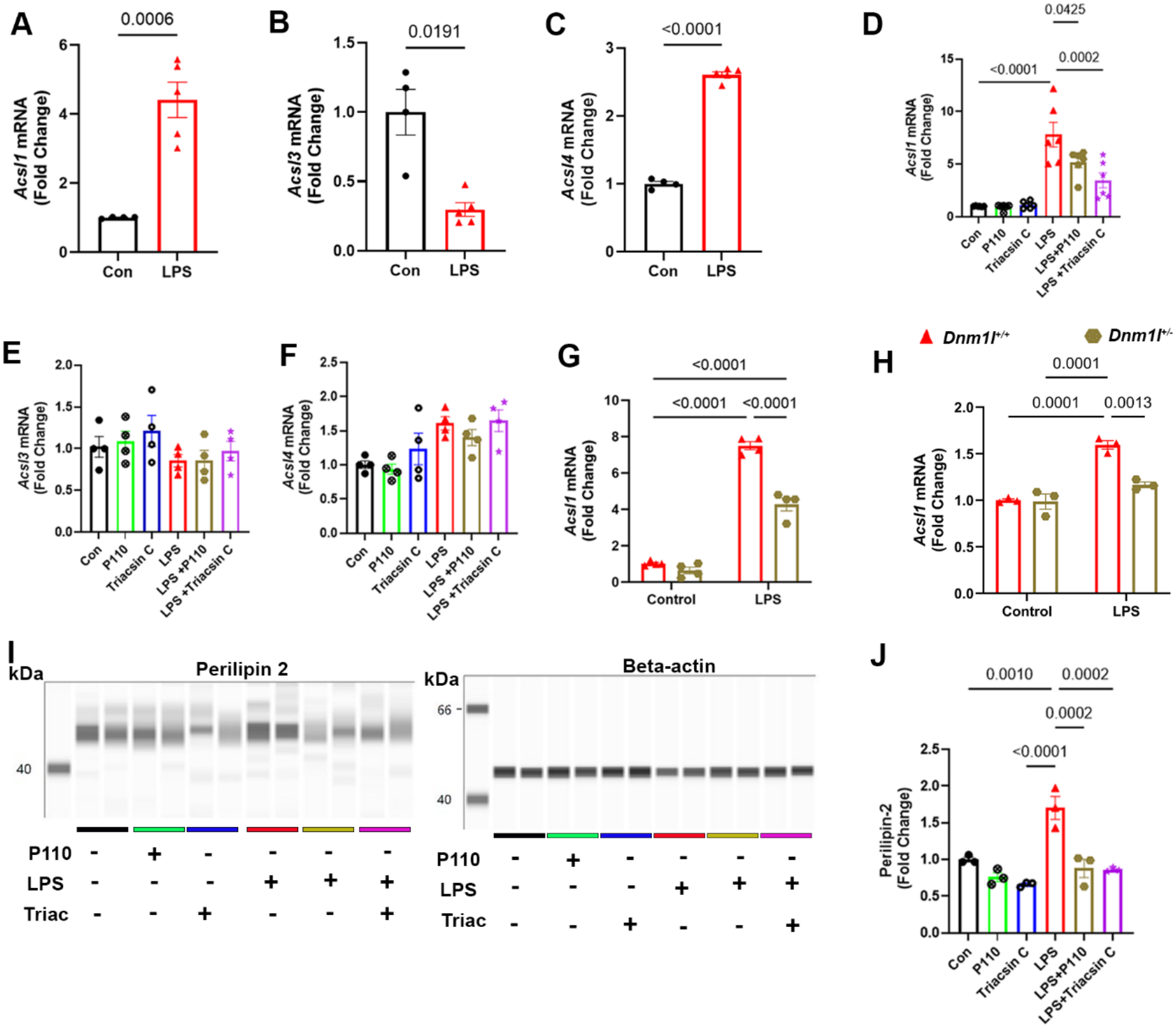
DRP1 Regulates Lipid Droplet Accumulation Through Transcriptional Regulation of *Acsl1*. **(A-C**) RNA-Seq data from LPS-treated mouse primary microglia (LPS 100ng/mL, 24h) was accessed from GSE254217. After data processing and analysis, relative mRNA expressions of *Acsl1, Acsl3*, and *Acsl4* were quantified (n=3 independent experiments per group). (**D-F**) Primary mouse microglia cultures were treated with LPS in presence or absence of a DRP1 inhibitor (P110, 1 μM, 24h) or an ACSL inhibitor (Triacsin C, 1 μM, 24h). Relative mRNA expression of *Acsl1, Acsl3,* and *Acsl4,* in *Dnm1l^+/+^* primary mouse microglia were determined by RT-qPCR (n=4-6 independent experiments per group). (G) Primary mouse microglia from *Dnm1l^+/+^* and *Dnm1l^+/-^* were treated with either LPS (100ng/mL) or control media for 24h, and mRNA levels of *Acsl1* were quantified by using qPCR (N=3 independent experiments). (H) 3-month-old *Dnm1l^+/+^* and *Dnm1l^+/-^* mice were injected with either LPS (1mg/kg/day) or an equal volume of saline for four consecutive days and analyzed by qPCR for the levels of *Acsl1,* n= 3 mice per genotype and experimental condition. (**I-J**) Capillary electrophoresis immunoblotting for perilipin-2 and beta-actin in wild-type primary microglia treated with LPS (100ng/mL, 24h) in the presence or absence of P110 (1 μM, 24h) or Triacsin C (1 μM, 24h), n = 3 independent biological replicates. Data were analyzed using Student’s t-test (A-C) for two groups, one-way ANOVA (D-F, J) for more than two groups, and two-way ANOVA (G-H) for two factors followed by Tukey’s post hoc test for multiple comparisons.

Genetic reduction of DRP1 provided an independent test of this relationship. LPS-induced *Acsl1* expression was reduced approximately two-fold in *Dnm1l*⁺^/^⁻ primary microglia relative to wild-type cells (Fig. 4G) and was similarly reduced in LPS-treated *Dnm1l*⁺^/^⁻ mice (Fig. 4H). Capillary immunoblotting further showed that P110 reduced perilipin-2 abundance to a degree comparable to Triacsin C, an inhibitor of ACSL (Fig. 4I-J; p<0.001). The observation that Triacsin C reduced both *ACSL1* mRNA and perilipin-2 suggests that suppression of ACSL activity produces feedback that attenuates lipid-storage. Its selective effect on *ACSL1* and perilipin-2 supports a closer link of ACSL1 with LPS-induced lipid-droplet accumulation.

Together, the pharmacological and genetic results place *Acsl1* downstream of DRP1 and support ACSL1-dependent lipid synthesis as a mechanism contributing to inflammatory LD accumulation.

### DRP1 Regulates *Acsl1* Through NF-κB Signaling

We recently showed that inflammatory activation promotes DRP1 nuclear accumulation, association with the *Rela* promoter, and increased NF-κB-dependent transcription [31]. NF-κB/p65 can in turn bind the *Acsl1* promoter and increase *Acsl1* transcription in macrophages [30]. Consistent with this proposed pathway (Fig. 5A), pharmacological DRP1 inhibition in primary microglia (Fig. 5B) and partial *Dnm1l* deletion in mice (Fig. 5C) attenuated LPS-induced *Rela* expression. To further define the role of the DRP1–NF-κB–ACSL1 pathway in LPS-induced lipid-droplet accumulation, primary mouse microglia were treated with the NF-κB inhibitor BAY 11-7082 in the presence or absence of LPS. BAY 11-7082 inhibits IκBα phosphorylation, thereby limiting NF-κB activation and nuclear translocation [41, 42]. BAY 11-7082 significantly attenuated LPS-induced *Acsl1* upregulation (*P* < 0.0001; Fig. 5D). We next quantified BODIPY-positive LDs in primary microglia treated with LPS in the presence or absence of BAY 11-7082. NF-κB inhibition markedly reduced LPS-induced LD accumulation, as did DRP1 inhibition (Fig. 5E-F). Collectively, these data support a sequential model in which DRP1-dependent regulation of *Rela* increases *Acsl1* expression and LD accumulation during inflammatory activation.

**Fig.5.**
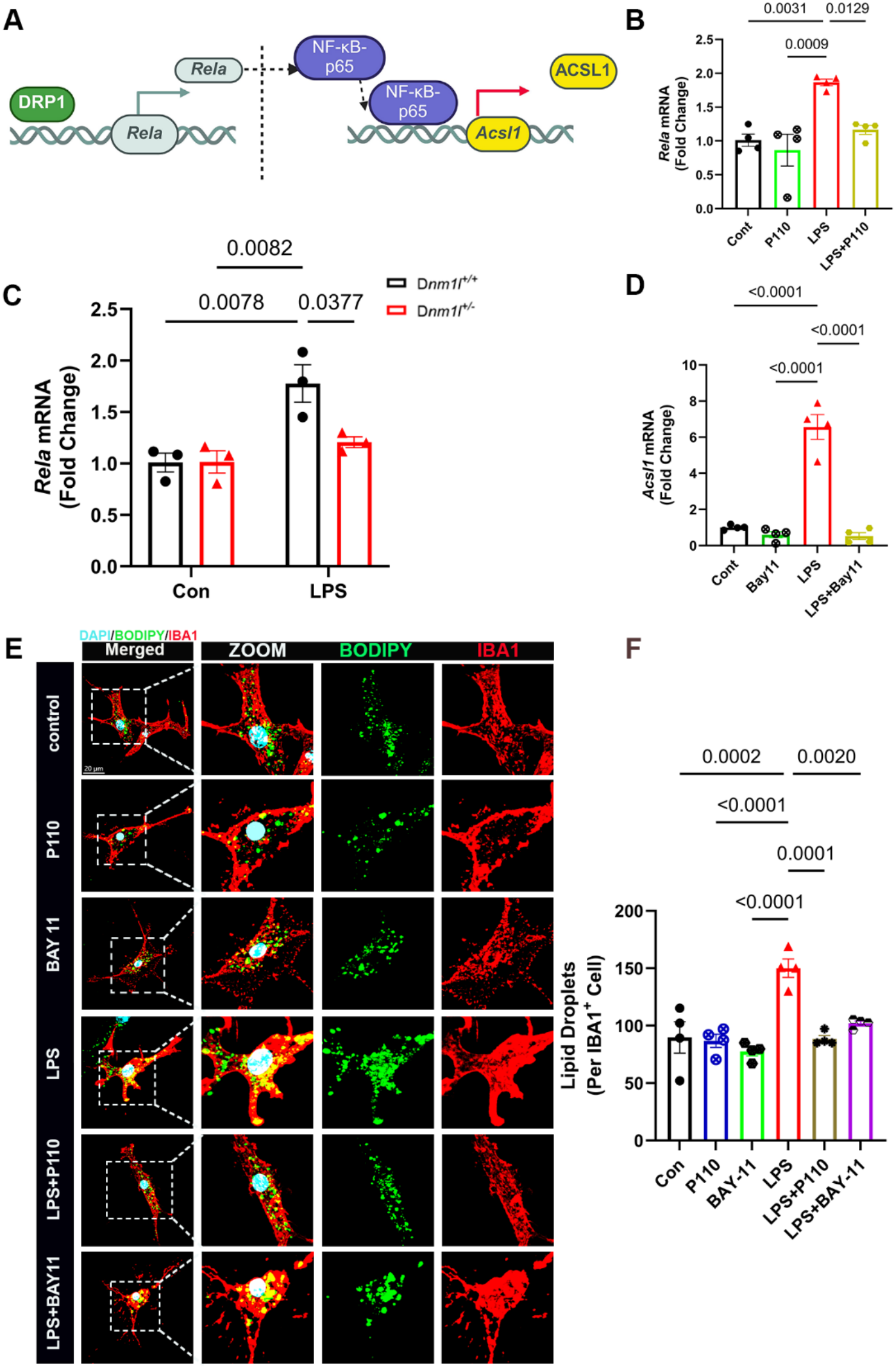
DRP1 Regulates Lipid Droplet Accumulation Through the *Rela-Acsl1* Axis. (A) Schematic illustration of the DRP1-*Rela-Acsl1* transcriptional regulation. DRP1 translocates to the nucleus and binds to the promoter of *Rela* to drive its transcription. NF-κB-p65 then binds to the *Acsl1* promoter and increases its transcriptional activity. (B) *Dnm1l^+/+^* primary mouse microglia cultures were treated with LPS (100ng/mL, 24h) in the presence or absence of P110 (1 μM, 24h). Relative mRNA expression of *Rela* was determined by RT-qPCR (n=4 independent experiments). (C) Relative mRNA expression of *Rela* in *Dnm1l^+/+^* and *Dnm1l^+/-^* mice injected with LPS (1mg/kg/day) or equal volume of saline for 4 days was determined by RT-qPCR (n= 3 mice per group). (D) Relative mRNA expression of *Acsl1* in *Dnm1l^+/+^* primary microglia treated with LPS (100ng/mL, 24h) in the presence or absence of BAY-11 (5μM, 24h), determined by RT-qPCR (n= 4 independent experiments). **(E-F)** Lipid droplets staining with BODIPY in primary *Dnm1l^+/+^* microglia treated with LPS in the presence or absence of BAY-11 (5μM, 24h) and its associated quantification. Data were analyzed using two-way ANOVA (C) or one-way ANOVA (B, D, F) followed by Tukey’s post hoc test for multiple comparisons.

### Reduced DRP1 Function Attenuates Neuroinflammation in Models With Lipid-Droplet Accumulation

Because LD accumulation and inflammatory activation are closely coupled [17, 28], we asked whether DRP1 reduction suppressed inflammatory signaling in the same models in which it reduced LD burden, namely, neuroinflammation induced by LPS and through natural aging. Our results show that first, in primary microglia, P110 decreased LPS-induced *Tnf*, *Il6*, *Il1b*, and *Lcn2* transcripts (Fig. 6A). Second, LPS-induced expression of the same genes was lower in *Dnm1l*⁺^/^⁻ than in *Dnm1l*⁺^/^⁺ microglia (Fig. 6B). Third, in aged ventral midbrain, partial DRP1 deficiency attenuated age-associated increases in *Tnf*, *Il6*, *Il1b*, and *Lcn2* mRNA (Fig. 6C) and reduced TNF-α, IL-6, IL-1β, and LCN2 protein levels (Fig. 6D). The concordance between pharmacological and genetic interventions across in vitro and in vivo models links DRP1 reduction to both lower LD burden and a less inflammatory tissue environment.

**Fig.6.**
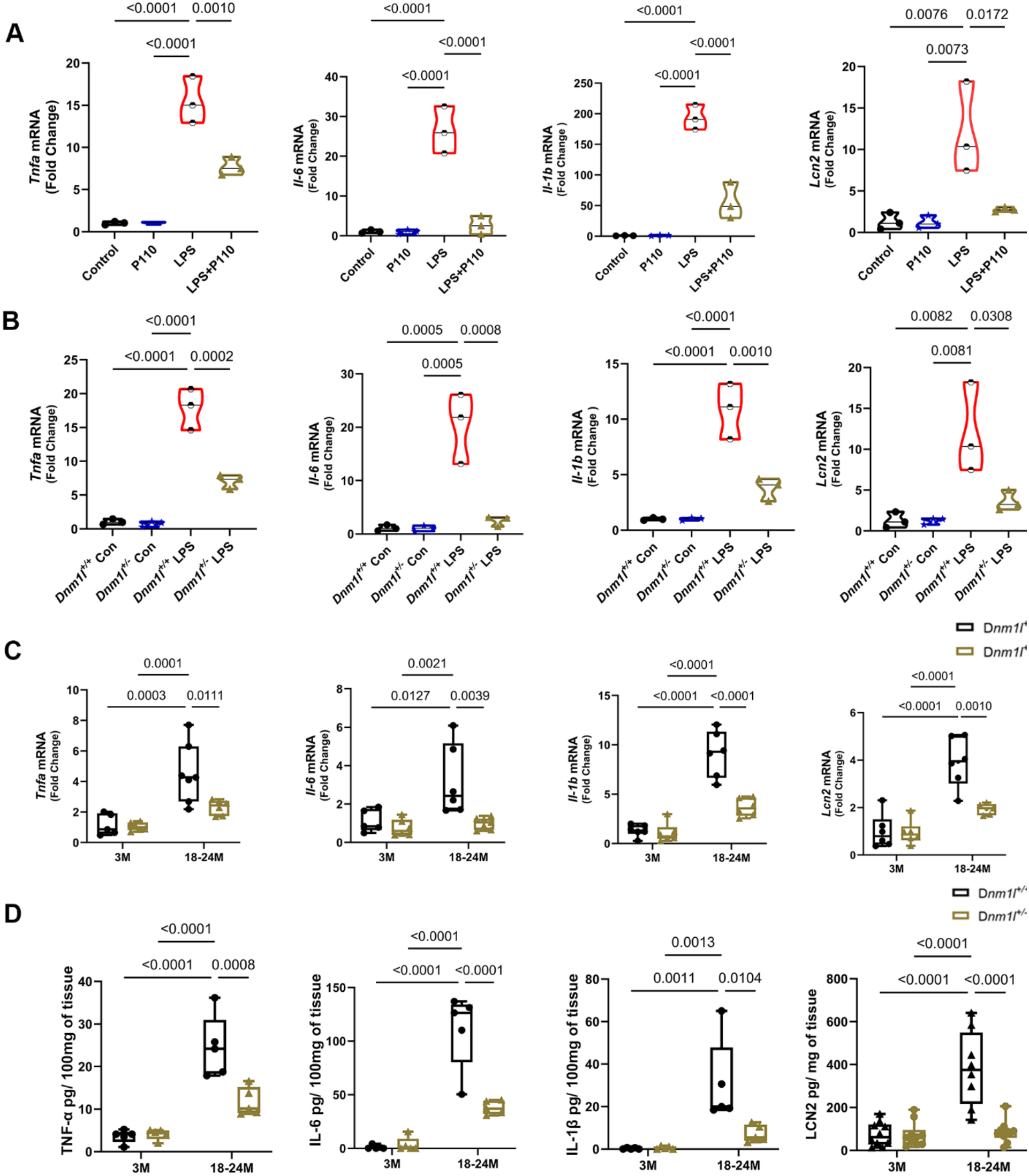
Reduced DRP1 function Attenuates Neuroinflammation in Models with Lipid Droplet accumulation. **(A)** Mouse primary microglia were treated with LPS (100 ng/ml, 24h) in the presence or absence of the P110 (1 μM, 24 h) and analyzed using RT-qPCR for *Tnfa, Il6*, *Il1b*, and *Lcn2* gene transcripts (n= 3 independent experiments per group). **(B)** Primary microglia from *Dnm1l^+/+^* (WT) and *Dnm1l^+/−^* (DRP1-Het) mice were treated with LPS (100 ng/ml, 24h) and analyzed using RT-qPCR for *Tnfa, Il6*, *Il1b*, and *Lcn2* gene transcripts (n= 3 independent experiments per group). **(C)** Ventral midbrain samples from 3-4-month- and 24-month-old *Dnm1l^+/+^* and *Dnm1l^+/-^* mice were collected and analyzed for the expression of pro-inflammatory markers *Tnfa, Il6*, *Il1b*, and *Lcn2* using RT-qPCR (n=6-8 per group, F =3-4, M=3-4). **(D)** Ventral midbrain samples from 3-4-month- and 24-month-old *Dnm1l^+/+^* and *Dnm1l^+/-^* mice. TNF-α, IL-6, IL-1β, and LCN2 concentrations were measured using electrochemiluminescence-based immunoassays on the Meso Scale Discovery (MSD) platform and normalized to the total protein concentration. (n=6-8 per group, F =3-4, M=3-4). Data were analyzed using two-way ANOVA (A, B, C) or one-way ANOVA (D) followed by Tukey’s post hoc test for multiple comparisons.

### Lipid-Droplet Accumulation in Human PD and Its Attenuation by DRP1 Deficiency in α-Synuclein-Overexpressing Mice

Aging and neuroinflammation are major contributors to PD, prompting us to examine whether the DRP1-associated LD phenotype extends to human disease and α-synuclein-driven pathology. We first analyzed single-nucleus RNA sequencing (snRNA-seq) data from postmortem substantia nigra pars compacta (SNpc) tissue from 15 individuals with PD and 14 non-PD controls (GSE243639) [43]. After quality control, normalization, integration, dimensionality reduction, and clustering, 77,816 high-quality nuclei resolved into 16 transcriptional clusters representing 10 major cell types (Fig. 7A; Supplementary Fig. 5). Oligodendrocytes occupied clusters 1, 3, 4, and 15; astrocytes clusters 0, 6, and 9; microglia clusters 2 and 13; DA neurons cluster 7; GABAergic neurons cluster 11; and another neuronal population cluster 8. Collectively, these data demonstrate clear transcriptional segregation of the major brain cell types and reveal marked within-cell-type heterogeneity, particularly among oligodendrocytes, astrocytes, and microglia. This transcriptional heterogeneity may reflect differences in cellular maturation, functional state, and regional identity.

**Fig. 7.**
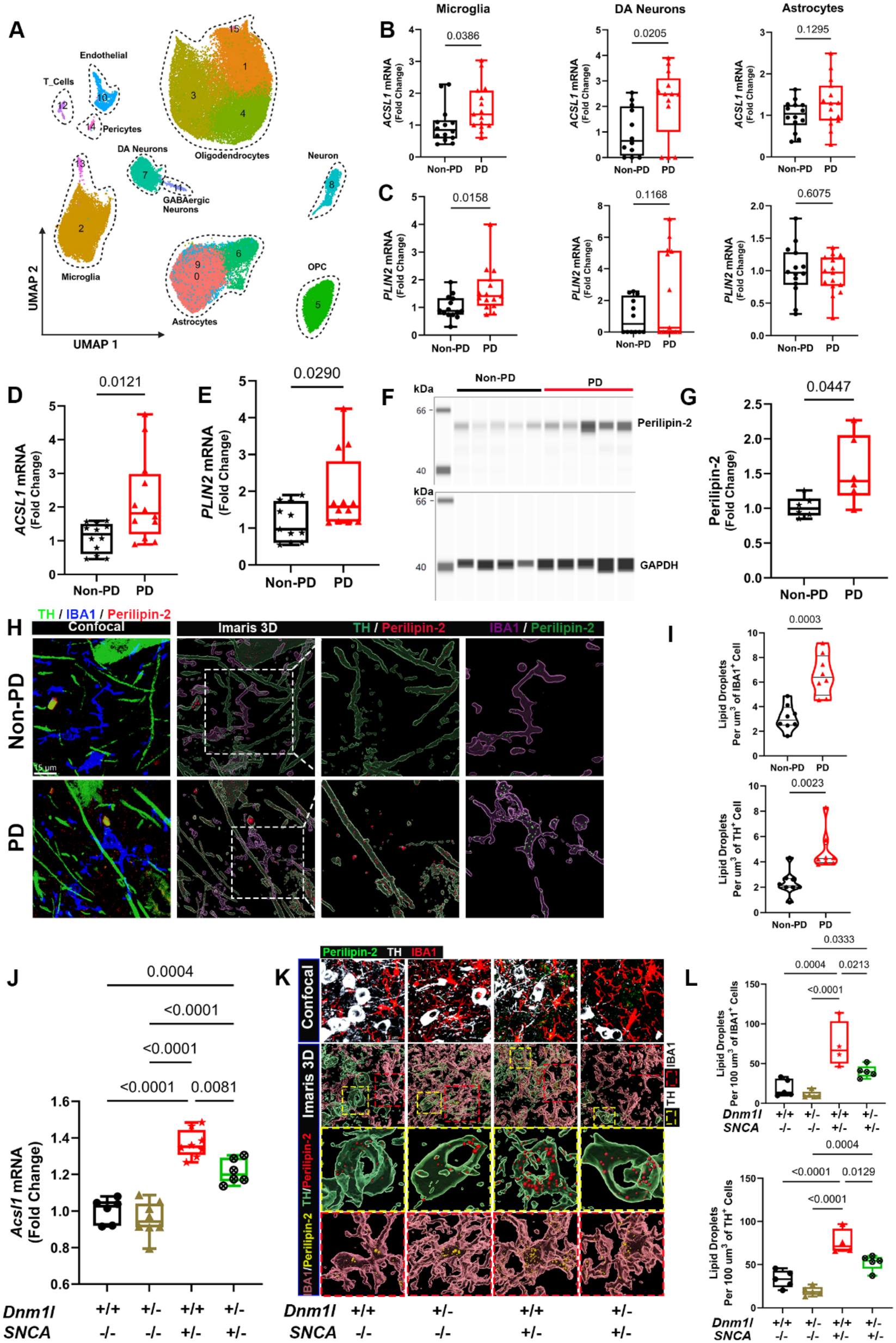
LD accumulation in PD patients and the role of DRP1 in LDs induced by α-syn in mice. **(A)** Uniform Manifold Approximation and Projection (UMAP) plot of 77,816 nuclei pooled from 15 PD and 14 non-PD, for both males and females. Each point represents one nucleus, positioned so that cells with overall similar gene expression patterns are plotted closer together; the x- and y-axes (UMAP1 and UMAP2) do not correspond to a measured quantity. They are a reduced 2D representation of a multi-dimensional dataset produced by UMAP algorithm. Colors indicate transcriptionally distinct cell populations (numbered 0-15). From these 16 distinct clusters, a total of 10 cell populations were identified as annotated and labeled with cell-type identities assigned using established marker genes (see Methods and Supplementary Fig. 5). (**B-C**) snRNA-seq data from 15 PD and 14 non-PD samples were pseudo-bulked to generate donor-level gene expression counts in microglia, DA neurons, and astrocytes for differential gene expression analysis (DGE). After DGE, normalized expression counts for *ACSL1* and *PLIN2* were extracted and plotted. (**D-E**) RT-qPCR analysis showing a significant elevation in *ACSL1* and *PLIN2* (encoding perilipin-2) mRNA levels in SNpc samples of Non-PD controls and PD patients (N=12 biological samples per group). (**F-G**) Representative blots and corresponding quantification of perilipin-2 levels using the capillary immunoblotting system, demonstrating a significant protein-level increase in PD samples compared to Non-PD controls (N=5-6 individual samples per group). (**H-I**) Representative confocal images and subsequent quantification of the number of perilipin-2 puncta in IBA1+ microglia and TH+ DA neurons in human postmortem SNpc brain sections (N= 7-8 samples per group) using Imaris 3-D rendering. (**J**) qPCR quantification of *Acsl1* mRNA expression in the ventral midbrain of 12-month-old α-synuclein-overexpressing mice with or without partial DRP1 knockout (N= 6-8 mice per genotype). **(J)** α-synuclein-overexpressing mice were crossed with *Dnm1l*^+/-^ mice to generate offspring with four genotypes, as shown. Ventral midbrain samples from 12-month-old mice were collected and analyzed for the expression of *Acsl1* using RT-qPCR (n=6-8 per group). (**K-L**) Representative images of lipid droplets (perilipin-2) in microglia (IBA1) and DA neurons (TH) from 12-month-old mice (N=4-5 animals per genotype) and their quantification using Imaris 3-D. Data are presented as Mean ± SEM. For two-group comparisons, an unpaired Student’s t-test was performed. For multi-factor analyses, a two-way ANOVA followed by Tukey’s post hoc test was performed.

For this study, we focused all downstream analyses on microglia, DA neurons, and astrocytes. Raw counts were aggregated by donor within each cell type, and differential gene expression (DGE) was tested between PD and non-PD donors. *ACSL1* was significantly increased in PD microglia and DA neurons but not astrocytes. *PLIN2,* which encodes perilipin-2, also increased in PD microglia; DA neurons showed a nonsignificant upward trend, possibly reflecting sparse *PLIN2* detection in neurons. Astrocytic *PLIN2* did not differ between groups (Fig. 7B-C). This pattern parallels the greater microglial and neuronal LD burden observed in the mouse models.

To examine pathways associated with LD-related transcriptional programs, donors were stratified into high- (≥75%) or low-LD (≤25%) groups based on computed LD scores derived from the combined expression of established LD-associated genes (*NAMPT, DPYD, CD163, PLIN2, PLIN4, DGAT1, DGAT2*). Differential gene expression analysis followed by gene set enrichment analysis (GSEA identified TNF-α signaling through NF-κB, interferon-γ response, and IL-6-JAK-STAT3 signaling among pathways enriched in high-LD microglia and DA neurons (Supplementary Fig. 6). Astrocytes showed the opposite enrichment pattern. This cell type-specific response is consistent with the reduced astrocytic LD accumulation reported in human PD compared with controls [44].

We independently validate the PD-associated increase in *ACSL1* using age- and sex-matched SNpc samples obtained from the NIH NeuroBioBank[45]. *ACSL1* and *PLIN2* transcripts were increased in PD tissue (Fig. 7D, E). Capillary immunoblotting confirmed increased perilipin-2 (Fig. 7F, G), and immunofluorescence showed increased perilipin-2-positive puncta in microglia and DA neurons (Fig. 7H, I). Together, the transcript, protein, and imaging measurements provide orthogonal evidence of altered ACSL1-LD biology in the PD substantia nigra.

Finally, we crossed transgenic mice overexpressing α-synuclein with *Dnm1l^+l-^* mice to test whether DRP1 contributes to α-synuclein-associated LD accumulation. At 12 months, α-synuclein overexpression increased *Acsl1* expression and LD burden, whereas partial *Dnm1l* deletion attenuated both effects (Fig. 7J-L). These findings extend the involvement of DRP1-ACSL1 from inflammatory and aging models to human PD tissue and an α-synuclein-overexpressing mouse model. The genetic interaction in mice supports DRP1 as a modifier of α-synuclein-associated lipid remodeling rather than merely a correlate of LD burden.

## Discussion

This study identifies DRP1 as an upstream regulator of inflammatory lipid remodeling and provides evidence for a DRP1-NF-κB-ACSL1 pathway that promotes LD accumulation. Four findings distinguish the work. First, the phenotype was reproduced across aging, repeated LPS exposure, α-synuclein overexpression, and human PD tissue. Second, genetic and pharmacological reduction of DRP1 converged on lower *Acsl1* expression, LD burden, and inflammatory signaling. Third, the effect was cell-type selective, with microglia showing the greatest LD accumulation, DA neurons an intermediate response, and astrocytes comparatively little change. Fourth, the data connect DRP1’s recently described nuclear function [31] to inflammatory output. Together, these findings indicate that DRP1 does more than change in parallel with LDs. The advance is mechanistic, in that reducing DRP1 interrupts a transcriptional program that couples inflammatory activation to the channeling of fatty acids into LDs.

LDs can protect cells by sequestering potentially toxic fatty acids, but persistent accumulation can mark or reinforce dysfunctional cellular states [17, 38, 46, 47]. In immune cells, LDs also serve as regulated platforms for host-defense proteins and inflammatory lipid metabolism [48]. This dual function is important for interpreting our data. The increased LD burden observed after LPS exposure, during aging, and in PD may initially buffer lipid stress, yet sustained ACSL1-dependent storage coincides with increased cytokine expression and impaired microglial function [17, 21, 26, 29]. Accordingly, our findings do not imply that all LD formation is harmful. They identify a DRP1-sensitive pathway that becomes prominent in chronic or disease-associated contexts and may shift a compensatory lipid-storage response toward a persistent inflammatory state.

The lipidomic data provide an important systems-level context for the imaging results. Partial DRP1 deficiency did not broadly alter the metabolome, but it modified a subset of age-responsive lipids and markedly reduced the TG enrichment observed in aged wild-type mice. This selectivity argues against a generalized metabolic suppression and is consistent with altered partitioning of fatty acids into neutral-lipid stores. The reduction in PG species is also potentially relevant because phosphatidylglycerol is a precursor of cardiolipin and can reflect mitochondrial membrane remodeling; however, the present dataset does not establish which cells generate these lipidomic changes or whether individual TG and PG species directly drive the inflammatory phenotype. Cell-type-resolved lipidomics will be required to connect the bulk-tissue lipid signature to microglial LD biogenesis.

ACSL1 provides a plausible biochemical bridge between inflammatory transcription and LD formation. ACSL1 converts long-chain fatty acids to fatty acyl-CoAs that can enter glycerolipid synthesis, and its induction is required for aspects of inflammatory macrophage lipid remodeling [21, 27, 30]. Our data narrow this mechanism in microglia: LPS altered several ACSL isoforms, but DRP1 inhibition selectively attenuated *Acsl1*, and partial *Dnm1l* deletion reduced *Acsl1* in cultured microglia and brain tissue. P110 and Triacsin C also reduced perilipin-2 abundance. Because Triacsin C inhibits several ACSL isoforms, the isoform-specific conclusion rests primarily on the expression data and the prior ACSL1 literature, not on Triacsin C alone. Future studies combining direct ACSL1 loss-of-function, gain-of-function, and rescue experiments will be required to determine whether ACSL1 is necessary and sufficient for the DRP1-dependent phenotype. The NF-κB experiments position inflammatory transcription between DRP1 and ACSL1. DRP1 reduction lowered *Rela* expression, and inhibition of NF-κB signaling reduced both *Acsl1* induction and LD accumulation. Combined with our previous evidence that DRP1 activates the *Rela* promoter [31] and that NF-κB/p65 binds the *Acsl1* promoter [30], these results support a sequential pathway.

Cell-type differences further refine the biological significance of the pathway. Microglia consistently accumulated the most LDs, and high-LD microglial states were associated with *Dnm1l*, inflammatory pathways, and increased *ACSL1* and *PLIN2* in human PD. DA neurons also accumulated LDs, whereas astrocytes showed comparatively small changes. These patterns agree with cell-type-specific lipid storage reported in PD brain [44]. Given that astrocytes can accept neuron-derived fatty acids and buffer neuronal lipid stress [49], a low astrocytic LD burden could reflect efficient lipid turnover or export.

The α-synuclein findings connect this pathway to PD-relevant pathology. Lipid surfaces and LDs can influence α-synuclein conformation and aggregation [50–52], while α-synuclein can activate glial TLR4 signaling [53] and is associated with increased DRP1 in PD models and human tissue [45]. Partial *Dnm1l* deletion attenuated α-synuclein-induced *Acsl1* expression and LD accumulation, placing DRP1 upstream of a lipid response that may, in turn, influence α-synuclein proteostasis. These findings have two broader implications. Conceptually, they expand DRP1 from a mitochondrial fission GTPase to a regulator that coordinates inflammatory transcription with lipid storage. Translationally, they identify several points of intervention within one pathway: DRP1 nuclear signaling, NF-κB-dependent *Acsl1* transcription, and ACSL1-mediated fatty-acid activation. The strongest therapeutic rationale may lie in selectively disrupting the pathological nuclear function of DRP1, because complete or sustained inhibition of DRP1, NF-κB, or ACSL activity could impair physiological mitochondrial dynamics, host defense, or physiological lipid buffering.

In conclusion, the combined genetic, pharmacological, transcriptomic, lipidomic, and human-tissue data support a model in which DRP1 promotes NF-κB-dependent *Acsl1* expression, LD accumulation, and inflammatory activation (Fig. 8). The reproducibility of this relationship across aging, LPS exposure, α-synuclein overexpression, and human PD is a major strength. By identifying an upstream regulator of ACSL1-dependent lipid remodeling, this study provides a mechanistic explanation for how inflammatory signaling can generate LD-rich microglial states and establishes the DRP1-NF-κB-ACSL1 pathway as a testable target in aging and PD.

**Fig. 8.**
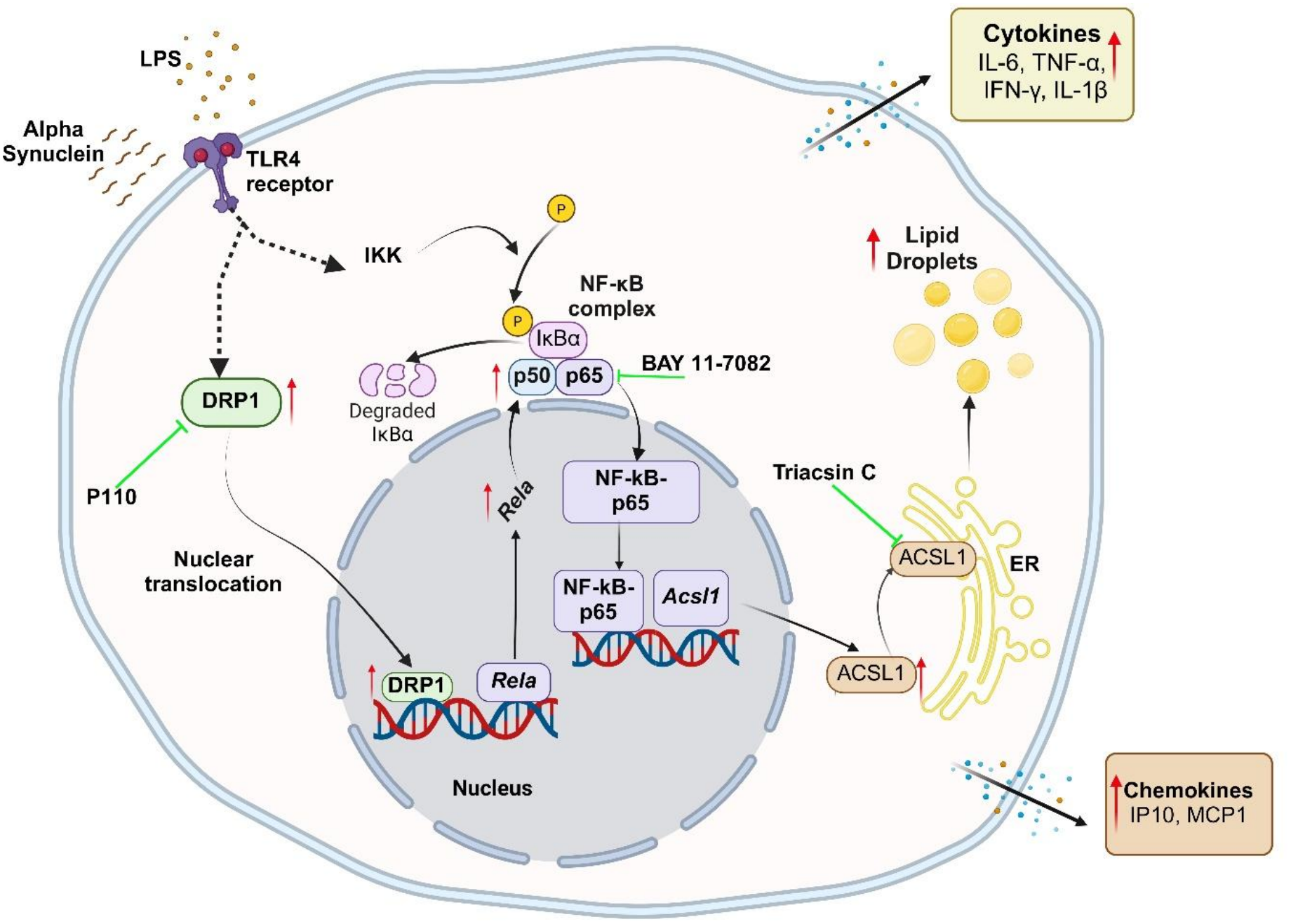
Proposed DRP1–NF-κB–ACSL1 Model of Lipid-Droplet Accumulation and Neuroinflammation. The signaling pathway is triggered by proinflammatory stimuli (LPS or α-synuclein) via the TLR4 receptor. Upon activation, DRP1 translocates from the cytosol to the nucleus, where it acts as a transcriptional regulator and binds to the *Rela* promoter, thereby upregulating NF-κB/p65 expression. Increased p65 levels promote the transcription of *Acsl1* and its protein ACSL1, which translocates to the endoplasmic reticulum (ER) where it activates fatty acids for LD formation. This cascade simultaneously enhances the production of proinflammatory cytokines and chemokines. Pharmacological inhibition (green arrows) at multiple sites along this pathway - using p110 (DRP1 inhibitor), BAY 11-7082 (NF-κB inhibitor), or Triacsin C (ACSL inhibitor) - effectively attenuates lipid accumulation and the associated inflammatory response. The red arrows indicate increased levels of protein, mRNA or LD. This diagram was created using BioRender. *Salehe, S. (2027)* https://BioRender.com/s3bah3a

### Limitations

The connection between DRP1 and LD biology may extend beyond transcriptional regulation. Mitochondrial morphology and positioning influence fatty-acid transfer between LDs and mitochondria during nutrient stress [48], while peridroplet mitochondria can acquire specialized bioenergetic properties that support LD expansion [54]. LD biogenesis may also preserve mitochondrial integrity by sequestering fatty acids released during autophagy and limiting their lipotoxic effects [55]. These findings raise the possibility that DRP1 regulates lipid storage through two separable mechanisms: a nuclear NF-κB–ACSL1 transcriptional program and its canonical regulation of mitochondrial dynamics. Although our experiments support the transcriptional mechanism, they do not determine the relative contributions of mitochondrial morphology, LD–mitochondria contacts, fatty-acid oxidation or lipophagy. Resolving these contributions will be mechanistically and therapeutically important for neuroinflammation because selectively inhibiting pathological nuclear DRP1–NF-κB–ACSL1 signaling, while preserving DRP1-dependent mitochondrial fission required for normal cellular function.

## Materials and Methods

### Animal Models and Treatments

All mice in this study were bred and maintained at the animal care facility of Florida International University (FIU). Animal care and procedures were approved and conducted in accordance with the FIU Institutional Animal Care and Use Committee (IACUC).

#### Aging DRP1-Het Mice

To generate the aging cohort, *Dnm1l*-deficient mice (previously described) [35] were utilized. We crossed DRP1-Het (*Dnm1l^+/-^*) mice with C57BL/6J (*Dnm1l^+/+^*) mice to create a cohort at 3-4 and 18-24 months of age. At each time point, we collected samples from both genotypes for downstream analyses: tissues for metabolomics/lipidomics were snap-frozen in liquid nitrogen; samples for protein and RNA analyses were snap-frozen on dry ice; and tissues intended for staining were collected after perfusion with saline and paraformaldehyde (PFA).

#### α-Synuclein and DRP1-Deficient Double Transgenic Mice

Human α-synuclein-overexpressing mice [C57BL/6N-Tg(Thy1-SNCA)15Mjff/J; stock #017682, The Jackson Laboratory; genotype *Dnm1l⁺/⁺:SNCA⁺/⁻*], which express wild-type human α-synuclein under control of the neuron-specific Thy1 promoter, were crossed with *Dnm1l*^+/-^ mice (*Dnm1l⁺/⁻:SNCA⁻/⁻*) to generate offspring carrying both a single functional copy of *Dnm1l* gene and a single copy of the human *SNCA* transgene (*Dnm1l⁺/⁻:SNCA⁺/⁻*, double-heterozygous mice). This cross allowed assessment of whether partial loss of DRP1 modifies α-synuclein-driven LD accumulation. The *Dnm1l⁺/⁺:SNCA⁻/⁻* and *Dnm1l⁺/⁻:SNCA⁻/⁻* served as controls.

#### Lipopolysaccharide (LPS) Treatment

For the LPS treatment, 3-month-old *Dnm1l*^+/-^ and *Dnm1l*^+/+^ mice received a single daily intraperitoneal (i.p.) injection of LPS (1 mg/kg) or an equivalent volume of saline for four consecutive days. This procedure was used recently to induce *in vivo* LD accumulation [17]. Twenty-four hours after the final injection, animals were saline-perfused, and samples were collected. The left hemi-brain was post-fixed in 4% PFA for histological staining, while the right hemi-brain was microdissected for protein and RNA extraction.

### Animal Perfusion and Sectioning

Unless otherwise stated for histological analysis, mice were transcardially perfused with 0.9% saline, followed by 4% paraformaldehyde (PFA) in 0.1 M phosphate buffer. Brains were harvested and post-fixed in 4% PFA for 24 hours at 4 °C. To provide cryoprotection, tissues were sequentially incubated in 15% and 30% sucrose solutions for 24 hours each at 4 °C until fully submerged. The brains were then snap-frozen in 2-methylbutane (isopentane), chilled to -50 °C to -60 °C, and then stored at -80 °C until sectioning. For sectioning, frozen samples were mounted in OCT (Optimal Cutting Temperature) medium and sectioned coronally at 30 µm using a cryostat. We collected free-floating sections in 0.1 M Tris-buffered saline (TBS) and washed them five times to remove residual OCT. For long-term storage, sections were transferred to a cryoprotectant solution [56] and stored at -20 °C. Before staining, sections were washed six times for 10 minutes each in TBS to ensure complete removal of the cryoprotectant.

### Aging Metabolomic and Lipidomic

To enable the simultaneous analysis of metabolites and lipids from a single sample, a biphasic solvent extraction was performed as described previously [57]. Briefly, 10 mg of tissue from the ventral midbrain of young (3 months) and old (24 months) mice (n = 10 per group for both *Dnm1l*^+/+^ and *Dnm1l*^+/-^) were homogenized in a chilled methanol-based homogenization buffer. A Methyl-tert-butyl ether (MTBE) solvent system (MTBE:MeOH:H₂O = 10:2:5, v/v) was then added to the homogenate. The mixture was vortexed and centrifuged for 10 min at 14,000 rpm at 4 °C to induce phase separation. The upper MTBE-rich organic phase was collected for untargeted lipidomic analysis, while the lower aqueous phase was reserved for untargeted metabolomics. We performed both lipidomic and metabolomic analyses using a high-resolution, high-mass-accuracy LC-Orbitrap mass spectrometry system. The mass-to-charge ratio (m/z) scanning range was set to 200–2,000 for lipids and 65–1,000 for polar metabolites. To ensure data quality and stability, a pooled Quality Control (QC) sample was injected at regular intervals throughout the LC-MS sequence. Following acquisition, feature assignment and peak integration were conducted, and the resulting peak area values were used as a proxy for relative concentration.

### RNA extraction and RT-qPCR

Total RNA was extracted from primary microglia seeded in a 96-well plate (20,000 cells per well in triplicate) or brain tissue (mice or human) using TRIzol (Thermo Fisher Scientific) following the manufacturer’s instructions. Total RNA concentration was measured using a Nanodrop (Thermo Fisher Scientific) following the manufacturer’s instructions. For reverse transcription, 1 μg of total RNA was converted to complementary DNA (cDNA) using iScript Reverse Transcription Supermix (Bio-Rad). qPCR was performed using TaqMan Fast Advanced Master Mix (Thermo Fisher Scientific) and TaqMan assays, followed by detection on the QuantStudio 6 real-time PCR system (Thermo Fisher Scientific). The Taqman assays used were *Lcn2* (mouse, assay ID: Mm01324470_m1, Thermo Fisher Scientific), *Acsl1* (mouse, assay ID: Mm00484217_m1, Thermo Fisher Scientific), *Acsl3* (mouse, assay ID: Mm01255804_m1, Thermo Fisher Scientific), *Acsl4* (mouse, assay ID: Mm00490331_m1, Thermo Fisher Scientific), *Il6* (mouse, assay ID: Mm00446190_m1, Thermo Fisher Scientific), *Il1b* (mouse, assay ID: Mm00434228_m1, Thermo Fisher Scientific), *Tnfα* (mouse, assay ID: Mm00443258_m1, Thermo Fisher Scientific), *Gapdh* (mouse, assay ID: Mm99999915_g1, Thermo Fisher Scientific), *ACSL1* (human, assay ID: Hs00960561_m1, Thermo Fisher Scientific), *PLIN2* (human, assay ID: Hs00605340_m1, Thermo Fisher Scientific), and *GAPDH* (human, assay ID: Hs02786624_g1, Thermo Fisher Scientific). Human GAPDH and mouse *Gapdh* served as internal controls. The reaction conditions were as follows: 50 °C for 2 min, 95 °C for 2 min, and 40 cycles of 95 °C for 1 s and 60 °C for 20 s. Relative quantification was performed using the 2^-ΔΔCT^ method.

### Primary Microglia Culture

Primary mouse microglia (PMM) were isolated and cultured from postnatal day 0 (P0) mouse pups, as previously described [31]. Briefly, following decapitation, whole brains were dissected, and the meninges were carefully removed. For cultures from *Dnm1l^+/-^* litters, isolated brains were temporarily stored in ice-cold Hibernate A medium supplemented with B27, GlutaMAX, penicillin–streptomycin, and DNase I (HABG) until genotyping was complete. The brains were then incubated in 0.25% trypsin at 37 °C for 15 minutes, with gentle inversion every 5 minutes. The resulting mixture was triturated and passed through a 70 μm cell strainer before being plated into culture flasks. The mixed glial cultures were maintained for 16 days in Dulbecco’s Modified Eagle Medium/Nutrient Mixture F-12 (DMEM/F12), supplemented with 10% heat-inactivated fetal bovine serum (HI-FBS), 2 mM L-glutamine, 1 mM sodium pyruvate, 1% non-essential amino acids, 15% fibroblast-conditioned medium (FCM), and 1% penicillin/streptomycin. A full medium change was performed on day 6 after the initial plating. On day 16, microglia were isolated from the mixed glial culture using the EasySep™ Mouse CD11b Positive Selection Kit II (cat. no. 18970, STEMCELL Technologies) and plated for subsequent experiments at a density of 20,000 cells per well in 96-well plates, 100,000-200,000 cells per well in 24-well plates, or 20,000 cells per well in chamber slides. For all treatment conditions, HI-FBS concentration was reduced to 2%, while the remaining media components were kept constant.

### Primary Microglia Treatment

To induce lipid droplet formation, primary mouse microglial cells cultured in 96-well plates, 6-well plates, or on poly-D-lysine-coated borosilicate coverslips in 24-well plates were treated with 100 ng/mL LPS for 24 hours in DMEM/F12 supplemented with 2% heat-inactivated FBS, 2 mM L-glutamine, 1 mM sodium pyruvate, 1% non-essential amino acids, 15% FCM, and 1% penicillin/streptomycin. Controls received culture media only. To inhibit lipid droplet formation, primary microglial cells were pretreated with 1 μM triacsin C or culture media for 30 minutes prior to LPS treatment. Cells were then treated with 100 ng/mL LPS, with or without 1 μM triacsin C, for 24 hours. To inhibit DRP1 or NF-κB, we added 1 μM P110 or 5 μM BAY 11-7082, respectively, alone and in combination with LPS in primary microglia cultures for 24 hours. After treatment, cells were either fixed for staining or collected in TRIzol or RIPA buffer for RNA and protein analysis, respectively.

### immunofluorescence Staining (IF)

#### Primary Microglia IF

Fixed primary microglia cells were subjected to immunostaining as described previously [31]. Briefly, cells were blocked with 5% normal goat serum (NGS) in 1x D-PBS (0.1% Triton X) for 1 hour at room temperature. After blocking, cells were then incubated with primary antibodies in 2% NGS in 1x D-PBS overnight with gentle shaking. The primary antibody used was rat anti-Iba1 (1:1000, cat. no. MA5-38266, Clone: HL22-RT, Invitrogen). After primary antibody incubation, cells were washed, and goat Alexa 568 conjugate secondary antibodies (Invitrogen) were used at a 1:1000 dilution and incubated for 1 hour on an orbital shaker at room temperature. For lipid droplet detection, BODIPY™493/503 (Cat. no. D3922, Invitrogen) was added after secondary antibody incubation and washing; cells were incubated with BODIPY™493/503 (1:2000) at room temperature for 15 minutes and then washed 3 times for 3 minutes each. Cover slips were then mounted onto slides using Prolong™ Gold anti-fade mount with DAPI (Thermo Fisher Scientific, cat. no. P36931). Images were captured using an FLUOVIEW FV10i (Olympus Corporation) automated laser-scanning confocal microscope.

#### Mouse Brain Sections

Cryopreserved brain sections were washed 6 times for 10 minutes in 0.1M TBS buffer before staining. Briefly, brain sections were blocked with 5% normal goat serum (NGS) or donkey serum in 0.1M TBS (0.3% Triton X) for 1 hour at room temperature. Sections were then incubated with primary antibodies in 2% NGS or donkey serum in 0.1M TBS overnight with gentle shaking. The primary antibodies used were rabbit Plin2 (1:2000, cat. no. 15294-1-AP, Proteintech), rat anti-Iba1 (1:1000, cat. no. MA5-38266, Clone: HL22-RT, Thermo Fisher), chicken GFAP (1:5000, cat.no. PA1-10004, Thermo Fisher), rabbit anti-Iba1 (1:1000, 019-19741, FUJIFILIM Biosciences), guinea pig anti-Iba1 (1:1000, hs-234308, synaptic systems), chicken anti-tyrosine hydroxylase (1:5000, ab76442, Abcam), mouse anti-tyrosine hydroxylase (1:500, MAB318, Millipore), and mouse anti-DRP1/DLP1 (1:500, 611113, BD Biosciences). After washing, Alexa Fluor 405, 488, 568, and 647 goat or donkey secondary antibodies (Invitrogen) were used at a 1:1000 dilution and incubated for 1 hour on an orbital shaker at room temperature. Sections were then washed, mounted onto slides, dried, and coverslipped using Prolong™ Gold anti-fade mount without DAPI (Thermo Fisher Scientific, cat. no. p10144). Images were acquired using a high-speed, high-resolution spinning-disk Andor Dragonfly 600 (Oxford Instruments) imaging system.

#### Paraffin-Embedded Human Sections

Formalin-fixed paraffin-embedded (FFPE) human brain sections were deparaffinized at 60°C for 2 hours, followed by sequential immersion in xylene and a graded ethanol series (100–50%) for 5 minutes each. Heat-induced epitope retrieval (HIER) was performed using a citrate-based unmasking solution (H-3300, Vector Laboratories) in a steamer for 20 minutes, followed by a 30 minutes cool-down at room temperature. Sections were then permeabilized and blocked for 2 hours in 1x PBS buffer containing 5% normal goat serum (NGS) and 0.5% Triton X-100. Primary antibodies were diluted in 1x PBS containing 3% NGS and 0.3% Triton X-100 and then incubated overnight at 4°C while shaking. The primary antibodies used were guinea-pig anti-IBA1(1:500, HS-234308, synaptic systems), rabbit anti-perilipin-2 (1:1000,15294-1-AP, proteintech), mouse anti-tyrosine hydroxylase (1:500, MAB318, Millipore). After rinsing in 1x PBS buffer, sections were incubated with goat Alexa Fluor-conjugated secondary antibodies (488, 568, and 647 nm) in 1x PBS containing 2% NGS for 1 hour at room temperature. Alexa Fluor 568 was used for perilipin-2 to avoid high background in the 488 and 647 channels. To minimize lipofuscin-associated background signal common in aged human neural tissue, sections were treated with 0.1% filtered Sudan Black B in 70% ethanol for 30 minutes, followed by a 70% ethanol rinse and multiple 1x PBS washes for 5 minutes each. Slides were mounted with ProLong Gold Antifade reagent, and images were acquired with an Andor Dragonfly high-speed, high-resolution confocal spinning-disk microscope system (Oxford Instruments).

#### Meso Scale Discovery (MSD) multiplex immunoassay

Ventral midbrain tissues from aging mice (3months and 18-24months) were weighed and homogenized in 1x Tris lysis buffer (150 mM NaCl, 1 mM EDTA, 1 mM EGTA, 1% Triton X-100, 20 mM Tris-HCl, pH 7.5) supplemented with a cocktails of protease and phosphatase inhibitors (1:100 dilution) at a ratio of 75 mg tissue per 0.5 mL ice-cold buffer. Samples were briefly Dounce-homogenized to reduce tissue size, then sonicated in Qsonica sonicator for 5 cycles of 10 s ON/10 s OFF at 50% amplitude to complete cell lysis. Lysed samples were incubated for 30 minutes at 4°C while rotating to ensure complete lysis. The suspension was then clarified by centrifuging at 13,000 x g for 15 min at 4 °C. Supernatants were collected, and protein concentrations were determined using the BCA assay (Thermal Fisher Scientific, cat. no. 23225). Pro-inflammatory cytokine levels in tissue lysates were measured using a custom U-PLEX mouse panel (lipocalin-2, IL-6, IL-1β, TNF-α, MCP-1 and IFN-γ) on the Meso Scale Discovery (MSD) platform following the manufacturer’s instructions. Plates were read using the MSD QuickPlex SQ 120, and data were analyzed with Discovery Workbench software (version 4.0.13). We normalized the measured concentration for each analyte to the total protein concentration of the loaded samples.

#### Capillary gel-free immunoblotting

Primary microglia cells treated with LPS in the presence or absence of P110 or Triacsin C were homogenized in 1x RIPA buffer (50 mM Tris-HCl, 150 mM NaCl, 1% NP-40 (or Triton X-100), 0.5% sodium deoxycholate, 0.1% SDS, 1 mM EDTA, pH 7.4) supplemented with a cocktail of protease and phosphatase inhibitors. After determining protein concentration with the Micro BCA kit (cat. no. 23235, Thermo Fisher Scientific), capillary immunoblotting was performed using the Jess™ system (ProteinSimple) with the 12–230 kDa Fluorescence Separation Module (cat. no. SM-FL004), as previously described [31]. Cell lysates or cytoplasmic protein extract of human SNpc samples (described previously) [45] were diluted in 0.1× sample buffer and mixed with 5× Fluorescent Master Mix (cat. no. PS-ST01EZ, ProteinSimple) to a final concentration of 0.5 µg/µL.

Samples were then denatured at 50°C for 30 minutes, and 3 µL of each sample was loaded into the capillary system. Primary antibodies used included rabbit anti-Plin2 (1:100, 15294-1-AP, ProteinTech), mouse beta - actin (1:100, 3700, Cell Signaling), and rabbit anti-GAPDH (1:100, 2118, Cell Signaling). Anti-rabbit and anti-mouse secondary antibodies were supplied through the appropriate detection module (cat. no. DM001, ProteinSimple). The capillary electrophoresis settings included 25 minutes for separation, 60 minutes for primary antibody incubation, and 30 minutes for secondary antibody incubation, with chemiluminescence detection. Acquired data were analyzed using Compass software v6.0 (ProteinSimple).

#### Human Tissue

All postmortem samples used in this study were obtained from the NIH NeuroBioBank as previously described [45]. Inclusion criteria for individuals with Parkinson’s disease were a clinical diagnosis of Parkinson’s disease and confirmatory neuropathology (Lewy bodies and dopaminergic neurodegeneration in the substantia nigra); age-matched control subjects were defined as individuals with no clinical diagnosis of Parkinson’s disease. Individuals with comorbidities were excluded from both the Parkinson’s disease and control groups. Because subjects were matched on sex and age, the sex distribution was 50% male in both the Parkinson’s disease and control groups, and mean (SD) age was 80.9 (4.1) and 81.0 (4.5) years for Parkinson’s disease and control subjects, respectively. Most subjects in both groups were Caucasian. One control subject had a markedly longer postmortem interval (PMI) than the rest of the cohort, inflating the mean and SD of PMI in the control group; we considered the potential influence of this high-PMI outlier in downstream analyses (Supplementary Table 4).

#### IMARIS Quantification

Imaris (Oxford Instruments, version 11) was used to create 3D renderings of images and to determine the number of LDs per cell and DRP1 volume and area per cell. The surface function was used to create 3D renderings of tyrosine hydroxylase (TH)-positive neurons, GFAP-positive astrocytes, and Iba1-positive microglia. The spot and surface functions were used to create a 3D rendering of perilipin-2 and DRP1 staining, respectively. The number of perilipin-2 spots inside the 3D rendering of TH-positive neurons, GFAP-positive astrocytes, or Iba1-positive microglia was determined using proximity filtering and exported for further analysis and plotting. For DRP1, there rendered DRP1 surface was filtered to obtain DRP1 inside microglia surface renders and exported for further analysis. In addition, volume and area metrics for Iba1, TH, and GFAP surface renderings were captured and used for normalization.

#### Lipid Droplets Quantification by CellProfiler

LD quantification in primary microglia was performed using CellProfiler (Broad Institute, Version 4.2.6) [58], based on the general BODIPY/CellProfiler workflow previously described [59]. Briefly, BODIPY and Iba1 images were imported and sorted by channel using the Images and NamesAndTypes modules, then converted to grayscale with the ColorToGray module. Microglia were segmented from the Iba1 channel using IdentifyPrimaryObjects to identify the soma, followed by IdentifySecondaryObjects to expand outward from each soma and capture the full cell body, including its processes. LDs were identified from the BODIPY channel using a second IdentifyPrimaryObjects module with a diameter range appropriate for droplet size and an intensity-based threshold correction factor to distinguish true signal from background. The RelateObjects module was then applied to assign individual LDs (children) to their microglia (parent). Per-cell metrics, including lipid droplet count, area, and volume, were exported via ExportToSpreadsheet.

#### RNA-Seq Data Analysis

RNA-seq count data and associated sample metadata were obtained from the NCBI Gene Expression Omnibus (GEO) under accession numbers GSE139946 and GSE254217, corresponding to flow-sorted, LPS-treated mouse microglia (in vivo) and LPS-treated primary mouse microglia (in vitro), respectively, using the GEOquery Bioconductor package (version 2.80.0) in R (version 4.6.0). Differential gene expression analysis was performed separately for each dataset using DESeq2 (version 1.52.0) [60]. For each dataset, a DESeqDataSet object was constructed from the raw count matrix and sample metadata. For the in vivo flow-sorted microglia dataset, lipid droplet (LD) status (high vs. low) was the primary covariate of interest; for the primary mouse microglia dataset, treatment (LPS vs. control) was the primary covariate of interest. Genes with fewer than 10 reads in at least as many samples as the smallest experimental group were excluded prior to model fitting. Size factors, gene-wise dispersion estimates, and differential expression were determined using the standard DESeq2 workflow with the default Wald test. Log2 fold-change estimates were shrunk using the apeglm method to improve effect-size stability and ranking. Genes were considered significantly differentially expressed at an adjusted p-value < 0.05. A volcano plot was generated for high vs low LD microglia using the EnhancedVolcano package (version 1.30.0), and normalized count data were exported for targeted analysis and plotting.

### Single-Nuclei RNA-Seq Data Analysis

#### Data Acquisition, Processing, Quality Control, and Filtering

We analyzed single-nucleus RNA-seq (snRNA-seq) data from 15 patients with sporadic Parkinson’s disease (PD) and 14 healthy controls without PD, originally described by Martirosyan et al. (2024) [43], with NCBI GEO accession: GSE243639. Raw count matrices, comprising sparse matrix files (.mtx), feature metadata (.tsv), and cellular barcodes (.tsv) for each individual, were downloaded and processed using the Seurat (v5.0) framework within the Positron IDE. Sample-specific clinical metadata were retrieved and integrated into the Seurat objects using the GEOquery package. The initial dataset consisted of 173,197 nuclei and 30,194 unique transcripts. To ensure high-quality transcriptional profiles, we excluded nuclei with low RNA content (<500 unique features), potential doublets (>6000 unique features), and a mitochondrial genome contribution >2%. The highly abundant lncRNA *MALAT1* was removed from the feature set to prevent bias in downstream clustering. To further eliminate technical doublets, we applied the scDblFinder algorithm (version 1.24.10) to each sample independently. After these rigorous quality control steps, 77,816 high-quality nuclei were retained for downstream analysis.

#### Normalization, Integration, Clustering, and Cell Type Annotation

To account for technical variation and differences in library size, we used the SCTransform workflow, regressing out the effect of mitochondrial percentage. To minimize batch effects across the 29 individual samples while preserving biological variation, we integrated the data using the Harmony algorithm via the IntegrateLayers function. Dimensionality reduction was conducted using Principal Component Analysis (PCA), and the resulting harmonized embedding was used to construct a Shared Nearest Neighbor (SNN) graph. Unsupervised clustering was performed at a resolution of 0.5, and cell clusters were visualized using Uniform Manifold Approximation and Projection (UMAP). A total of 16 unique clusters were obtained from 77, 816 nuclei. Cell type identities were assigned to clusters through a combination of expression of canonical lineage-specific marker genes and the Azimuth cell annotation reference package. Microglia were identified by the expression of CX3CR1 and AIF1 (Clusters 2 and 13), while dopaminergic (DA) neurons were defined by the expression of TH, SLC18A2 and SLC6A3 (Cluster 7). Astrocytes were annotated based on GFAP and ALDH1A1 expression (Clusters 0, 6, and 9). Other major populations, including Oligodendrocytes (*MBP*), OPCs (*VCAN*), and Endothelial cells (*CLDN5*), were identified using their respective established marker signatures.

#### Differential Gene Expression Analysis

For each of the three cell populations of interest (microglia, DA neurons, and astrocytes), raw UMI counts from the RNA assay were summed across all nuclei belonging to a given donor, producing one pseudobulk count per gene per donor per cell type (Seurat v5.5.1, JoinLayers()) [61]. We excluded donors contributing fewer than 3 nuclei to a given cell type from that cell type’s pseudobulk matrix. Differential gene expression was tested with DESeq2 (v1.52.0) on the pseudobulk count matrices. Two comparisons were performed for each cell type, comparing PD vs Non-PD (design ∼ Clinical Diagnosis + Age + Sex + PMI and high- vs low-lipid-droplet (LD) burden donors, tested separately within each PD/non-PD stratum (design ∼ LD_Group + Age + Sex + PMI). Size factors were estimated by median-of-ratios, and each contrast was tested with a Wald test; BH-adjusted p < 0.05 defined significance, with log2FC = 0.5 as the threshold for significant differentially expressed genes. Before differential gene expression, we ran PrepSCTFindMarkers on the integrated SCT assay to ensure valid statistical comparisons across the harmonized sample layers.

#### LD Module Score and Classification

Per-nucleus LD burden was scored via AddModuleScore() using *NAMPT*, *DPYD*, *CD163*, *PLIN2*, *PLIN4*, *DGAT1*, *DGAT2* - combining LD-biogenesis genes. Donors were classified as High LD if LD ≥ 75% and low LD if LD ≤ 25% within each cell-type and condition stratum.

#### Gene Set Enrichment Analysis (GSEA)

Gene set enrichment analysis (GSEA) was performed using fgsea (v1.38.0) against the MSigDB Hallmark collection, with genes pre-ranked by each model’s Wald statistic. Enrichment was run with nPermSimple = 10,000 and a fixed random seed for reproducibility. We applied Benjamini–Hochberg (BH) correction for multiple testing.

#### Metabolomic and Lipidomic Data Analysis

Before statistical analysis, non-informative variables were removed using an interquartile range (IQR)-based low-variance filter (25%), which excludes features that are near-constant across experimental conditions and are therefore unlikely to be biologically informative. Feature filtering was performed independently of sample phenotype (Age, Genotype), so no group information influenced which features were retained. The retained features were log-transformed and Pareto-scaled to address right-skewness in the data. Normalized and scaled data were analyzed using Two-Way Analysis of Variance (ANOVA) and regression analysis, with adjustment for the family-wise error rate for multiple comparisons using the false discovery rate (FDR) method. Further analysis involved pathway enrichment using both the significant metabolites/Lipids and full-table pathway analysis methods. All the analyses were performed using the MetaboAnalyst web server and its R package. Lipid pathway enrichment analysis was conducted using the LIPEA web server, which provides methods and tools for overrepresentation analysis.

#### Statistical Analyses

Unless otherwise stated, all technical replicates were averaged to generate individual (animal/subject/experiment) means, which were treated as sample size units. For two-group comparisons, a student’s t-test was performed. For experiments with more than two treatment groups, a one-way analysis of variance (ANOVA) was used to compare group means. For two factors, a two-way analysis of variance (ANOVA) was used to compare the mean difference between groups, followed by a post hoc test (Tukey) for multiple comparison adjustment. Normality and equality of variance were confirmed before statistical testing. The significance level was set at p < 0.05.

## Data Availability

All data supporting the findings of this study are available in the article, as well as in the supplementary information and Source Data files. For all publicly available data and resources, appropriate accession identifiers and citations are provided. For any additional data inquiries, please reach out to the authors.

## Authors’ Contributions

Conceptualized and designed the research: SS, KT Performed experiments: SS, RF, HB, YJ, HG, YL.

Data analysis and interpretation: SS, RF, HB, YJ, HG, QF, YL, KT

Drafting and revision of the manuscript: SS, KT

## Acknowledgements

Not applicable

## REFERENCES

1. Wolf SA, Boddeke HWGM, Kettenmann H: Microglia in Physiology and Disease. Annu Rev Physiol 2017, 79:619–643.

2. Eggen BJL, Kooistra SM: Microglial states revisited: from homeostasis to disease. Nature Reviews Neuroscience 2026, 27:676–686.

3. Vidal-Itriago A, Radford RAW, Aramideh JA, Maurel C, Scherer NM, Don EK, Lee A, Chung RS, Graeber MB, Morsch M: Microglia morphophysiological diversity and its implications for the CNS. Front Immunol 2022, 13:997786.

4. Matsuba Y, Nagata K, Kadota Y, Sahara N, Saido TC, Hashimoto S: Rod-shaped microglia represent a morphologically distinct subpopulation of disease-associated microglia. J Neuroinflammation 2025, 22:184.

5. Henze DE, Tsai AP, Wyss-Coray T, Quake SR: Simultaneous spatial transcriptomics and morphology profiling as tools to explore how microglia change with age. Nature Aging 2026, 6:869–885.

6. Guvenek A, Parikshak N, Zamolodchikov D, Gelfman S, Moscati A, Dobbyn L, Stahl E, Shuldiner A, Coppola G: Transcriptional profiling in microglia across physiological and pathological states identifies a transcriptional module associated with neurodegeneration. Communications Biology 2024, 7:1168.

7. Hammond TR, Dufort C, Dissing-Olesen L, Giera S, Young A, Wysoker A, Walker AJ, Gergits F, Segel M, Nemesh J, et al: Single-Cell RNA Sequencing of Microglia throughout the Mouse Lifespan and in the Injured Brain Reveals Complex Cell-State Changes. Immunity 2019, 50:253–271.e256.

8. Olah M, Menon V, Habib N, Taga MF, Ma Y, Yung CJ, Cimpean M, Khairallah A, Coronas-Samano G, Sankowski R, et al: Single cell RNA sequencing of human microglia uncovers a subset associated with Alzheimer’s disease. Nature Communications 2020, 11:6129.

9. Stratoulias V, Venero JL, Tremblay MÈ, Joseph B: Microglial subtypes: diversity within the microglial community. The EMBO Journal 2019, 38:e101997.

10. Xue J, Schmidt Susanne V, Sander J, Draffehn A, Krebs W, Quester I, De Nardo D, Gohel Trupti D, Emde M, Schmidleithner L, et al: Transcriptome-Based Network Analysis Reveals a Spectrum Model of Human Macrophage Activation. Immunity 2014, 40:274–288.

11. Baik SH, Kang S, Lee W, Choi H, Chung S, Kim J-I, Mook-Jung I: A Breakdown in Metabolic Reprogramming Causes Microglia Dysfunction in Alzheimer’s Disease. Cell Metab 2019, 30:493–507.e496.

12. Bennett FC, Liddelow SA: Microglia Metabolic Breakdown Drives Alzheimer’s Pathology. Cell Metab 2019, 30:405–406.

13. Zimmermann JA, Lucht K, Stecher M, Badhan C, Glaser KM, Epple MW, Koch LR, Deboutte W, Manke T, Ebnet K, et al: Functional multi-organelle units control inflammatory lipid metabolism of macrophages. Nat Cell Biol 2024, 26:1261–1273.

14. Liu J, Chen Y, O’Neill L: Phospholipid metabolism in innate immunity and inflammation: from basic to clinic. Immunity & Inflammation 2025, 1:6.

15. Block ML, Zecca L, Hong J-S: Microglia-mediated neurotoxicity: uncovering the molecular mechanisms. Nature Reviews Neuroscience 2007, 8:57–69.

16. Claes C, Danhash EP, Hasselmann J, Chadarevian JP, Shabestari SK, England WE, Lim TE, Hidalgo JLS, Spitale RC, Davtyan H, Blurton-Jones M: Plaque-associated human microglia accumulate lipid droplets in a chimeric model of Alzheimer’s disease. Mol Neurodegener 2021, 16:50.

17. Marschallinger J, Iram T, Zardeneta M, Lee SE, Lehallier B, Haney MS, Pluvinage JV, Mathur V, Hahn O, Morgens DW, et al: Lipid-droplet-accumulating microglia represent a dysfunctional and proinflammatory state in the aging brain. Nat Neurosci 2020, 23:194– 208.

18. Zhang W, Xu L, Zhu L, Liu Y, Yang S, Zhao M: Lipid Droplets, the Central Hub Integrating Cell Metabolism and the Immune System. Front Physiol 2021, 12:746749.

19. Deng X, Luo Y, Gao Y, Wu T: Long-chain acyl-CoA synthetases: biological functions, diseases and therapeutic targets. Molecular Biomedicine 2025, 6:117.

20. Pol A, Gross SP, Parton RG: Biogenesis of the multifunctional lipid droplet: Lipids, proteins, and sites. J Cell Biol 2014, 204:635–646.

21. Al-Rashed F, Haddad D, Al Madhoun A, Sindhu S, Jacob T, Kochumon S, Obeid LM, Al-Mulla F, Hannun YA, Ahmad R: ACSL1 is a key regulator of inflammatory and macrophage foaming induced by short-term palmitate exposure or acute high-fat feeding. iScience 2023, 26:107145.

22. Kassan A, Herms A, Fernández-Vidal A, Bosch M, Schieber NL, Reddy BJN, Fajardo A, Gelabert-Baldrich M, Tebar F, Enrich C, et al: Acyl-CoA synthetase 3 promotes lipid droplet biogenesis in ER microdomains. J Cell Biol 2013, 203:985–1001.

23. Lin J, Zhang P, Liu W, Liu G, Zhang J, Yan M, Duan Y, Yang N: A positive feedback loop between ZEB2 and ACSL4 regulates lipid metabolism to promote breast cancer metastasis. eLife 2023, 12:RP87510.

24. Luo Q, Das A, Oldoni F, Wu P, Wang J, Luo F, Fang Z: Role of ACSL5 in fatty acid metabolism. Heliyon 2023, 9:e13316.

25. Fernandez RF, Kim SQ, Zhao Y, Foguth RM, Weera MM, Counihan JL, Nomura DK, Chester JA, Cannon JR, Ellis JM: Acyl-CoA synthetase 6 enriches the neuroprotective omega-3 fatty acid DHA in the brain. Proceedings of the National Academy of Sciences 2018, 115:12525– 12530.

26. Han C, Wang H, Zhang M, Wu L, Wang A, Yang P, Gao Y, Zhang C, Gao J, Xue T, et al: Activated TBK1 promotes ACSL1-mediated microglia lipid droplet accumulation and neuroinflammation in Parkinson’s disease. J Neuroinflammation 2025, 22:190.

27. Rubinow KB, Wall VZ, Nelson J, Mar D, Bomsztyk K, Askari B, Lai MA, Smith KD, Han MS, Vivekanandan-Giri A, et al: Acyl-CoA Synthetase 1 Is Induced by Gram-negative Bacteria and Lipopolysaccharide and Is Required for Phospholipid Turnover in Stimulated Macrophages. J Biol Chem 2013, 288:9957–9970.

28. Stephenson RA, Sepulveda J, Johnson KR, Lita A, Gopalakrishnan J, Acri DJ, Beilina A, Cheng L, Yang LG, Root JT, et al: Triglyceride metabolism controls inflammation and microglial phenotypes associated with APOE4. Cell Rep 2025, 44:115961.

29. Haney MS, Pálovics R, Munson CN, Long C, Johansson PK, Yip O, Dong W, Rawat E, West E, Schlachetzki JCM, et al: APOE4/4 is linked to damaging lipid droplets in Alzheimer’s disease microglia. Nature 2024, 628:154–161.

30. Thevkar-Nagesh P, Habault J, Voisin M, Ruff SE, Ha S, Ruoff R, Chen X, Rawal S, Zahr T, Szabo G, et al: Transcriptional regulation of Acsl1 by CHREBP and NF-kappa B in macrophages during hyperglycemia and inflammation. PLoS One 2022, 17:e0272986.

31. Lai Y, Fan RZ, Brown HJ, Salehe SS, Tieu EK, Tieu K: DRP1 induces neuroinflammation via transcriptional regulation of NF-κB. Nature Communications 2026, 17:4032.

32. Camandola S, Mattson MP: Brain metabolism in health, aging, and neurodegeneration. The EMBO Journal 2017, 36:1474–1492.

33. Ding J, Ji J, Rabow Z, Shen T, Folz J, Brydges CR, Fan S, Lu X, Mehta S, Showalter MR, et al: A metabolome atlas of the aging mouse brain. Nature Communications 2021, 12:6021.

34. Mutlu AS, Duffy J, Wang MC: Lipid metabolism and lipid signals in aging and longevity. Dev Cell 2021, 56:1394–1407.

35. Fan RZ, Sportelli C, Lai Y, Salehe SS, Pinnell JR, Brown HJ, Richardson JR, Luo S, Tieu K: A partial Drp1 knockout improves autophagy flux independent of mitochondrial function. Mol Neurodegener 2024, 19:26.

36. Yu J, Li F, Chen X-j, Mou C, Yao D, Bi Z, Chen X, Du L, Feng Z, Zhang X, et al: Characterizing the metabolomes of microglia, astrocytes and neurons in ageing and Alzheimer’s brains. Nat Cell Biol 2026, 28:1031–1048.

37. Khalaf F, Barayan D, Saldanha S, Jeschke MG: Metabolaging: a new geroscience perspective linking aging pathologies and metabolic dysfunction. Metabolism 2025, 166:156158.

38. Zadoorian A, Du X, Yang H: Lipid droplet biogenesis and functions in health and disease. Nature Reviews Endocrinology 2023, 19:443–459.

39. Sung S, Kim H-J, Cha SJ, Nahm M, Kim SH, Kwon M-S: Microglial lipid droplets as therapeutic targets in age-related neurodegenerative diseases. npj Aging 2026, 12:2.

40. Lenoel I, Ribon M, Lorenc F, Diebold A, Philibert CE, Robaldo D, Badsi M, Perronnet J, Lameth J, Berriat F, et al: ALS/FTD-linked TBK1 deficiency in microglia induces an aged-like microglial signature and drives social recognition deficits in mice. Nature Communications 2025, 16:7951.

41. Pierce JW, Schoenleber R, Jesmok G, Best J, Moore SA, Collins T, Gerritsen ME: Novel Inhibitors of Cytokine-induced IκBα Phosphorylation and Endothelial Cell Adhesion Molecule Expression Show Anti-inflammatory Effects in Vivo. J Biol Chem 1997, 272:21096–21103.

42. Lee J, Rhee MH, Kim E, Cho JY: BAY 11-7082 Is a Broad-Spectrum Inhibitor with Anti-Inflammatory Activity against Multiple Targets. Mediators Inflamm 2012, 2012:416036.

43. Martirosyan A, Ansari R, Pestana F, Hebestreit K, Gasparyan H, Aleksanyan R, Hnatova S, Poovathingal S, Marneffe C, Thal DR, et al: Unravelling cell type-specific responses to Parkinson’s Disease at single cell resolution. Mol Neurodegener 2024, 19:7.

44. Brekk OR, Honey JR, Lee S, Hallett PJ, Isacson O: Cell type-specific lipid storage changes in Parkinson’s disease patient brains are recapitulated by experimental glycolipid disturbance. Proceedings of the National Academy of Sciences 2020, 117:27646–27654.

45. Brown HJ, Fan RZ, Bell R, Salehe SS, Martínez CM, Lai Y, Tieu K: Imbalanced mitochondrial dynamics in human PD and α-synuclein mouse brains. Neurobiol Dis 2025, 212:106976.

46. Islimye E, Girard V, Gould AP: Functions of Stress-Induced Lipid Droplets in the Nervous System. Frontiers in Cell and Developmental Biology 2022, 10:863907.

47. Olzmann JA, Carvalho P: Dynamics and functions of lipid droplets. Nature Reviews Molecular Cell Biology 2019, 20:137–155.

48. Rambold AS, Cohen S, Lippincott-Schwartz J: Fatty Acid Trafficking in Starved Cells: Regulation by Lipid Droplet Lipolysis, Autophagy, and Mitochondrial Fusion Dynamics. Dev Cell 2015, 32:678–692.

49. Ioannou MS, Jackson J, Sheu S-H, Chang C-L, Weigel AV, Liu H, Pasolli HA, Xu CS, Pang S, Matthies D, et al: Neuron-Astrocyte Metabolic Coupling Protects against Activity-Induced Fatty Acid Toxicity. Cell 2019, 177:1522–1535.e1514.

50. Girard V, Jollivet F, Knittelfelder O, Celle M, Arsac J-N, Chatelain G, Van den Brink DM, Baron T, Shevchenko A, Kühnlein RP, et al: Abnormal accumulation of lipid droplets in neurons induces the conversion of alpha-Synuclein to proteolytic resistant forms in a Drosophila model of Parkinson’s disease. PLoS Genet 2021, 17:e1009921.

51. Hardenberg MC, Sinnige T, Casford S, Dada ST, Poudel C, Robinson EA, Fuxreiter M, Kaminksi CF, Kaminski Schierle GS, Nollen EAA, et al: Observation of an α-synuclein liquid droplet state and its maturation into Lewy body-like assemblies. J Mol Cell Biol 2021, 13:282–294.

52. Cole NB, Murphy DD, Grider T, Rueter S, Brasaemle D, Nussbaum RL: Lipid Droplet Binding and Oligomerization Properties of the Parkinson’s Disease Protein α-Synuclein. J Biol Chem 2002, 277:6344–6352.

53. Fellner L, Irschick R, Schanda K, Reindl M, Klimaschewski L, Poewe W, Wenning GK, Stefanova N: Toll-like receptor 4 is required for α-synuclein dependent activation of microglia and astroglia. Glia 2013, 61:349–360.

54. Benador IY, Veliova M, Mahdaviani K, Petcherski A, Wikstrom JD, Assali EA, Acín-Pérez R, Shum M, Oliveira MF, Cinti S, et al: Mitochondria Bound to Lipid Droplets Have Unique Bioenergetics, Composition, and Dynamics that Support Lipid Droplet Expansion. Cell Metab 2018, 27:869–885.e866.

55. Nguyen TB, Louie SM, Daniele JR, Tran Q, Dillin A, Zoncu R, Nomura DK, Olzmann JA: DGAT1-Dependent Lipid Droplet Biogenesis Protects Mitochondrial Function during Starvation-Induced Autophagy. Dev Cell 2017, 42:9–21.e25.

56. Livingston JN, Unger JW: Immunohistochemical localization and biochemical analysis of tyrosine kinases in the central nervous system. Neuroprotocols 1992, 1:193–200.

57. Jasbi P, Shi X, Chu P, Elliott N, Hudson H, Jones D, Serrano G, Chow B, Beach TG, Liu L, et al: Metabolic Profiling of Neocortical Tissue Discriminates Alzheimer’s Disease from Mild Cognitive Impairment, High Pathology Controls, and Normal Controls. J Proteome Res 2021, 20:4303–4317.

58. Stirling DR, Swain-Bowden MJ, Lucas AM, Carpenter AE, Cimini BA, Goodman A: CellProfiler 4: improvements in speed, utility and usability. BMC Bioinformatics 2021, 22:433.

59. Schüssele DS, Haller PK, Haas ML, Hunter C, Sporbeck K, Proikas-Cezanne T: Autophagy profiling in single cells with open source CellProfiler-based image analysis. Autophagy 2023, 19:338–351.

60. Love MI, Huber W, Anders S: Moderated estimation of fold change and dispersion for RNA-seq data with DESeq2. Genome Biol 2014, 15:550.

61. Hao Y, Stuart T, Kowalski MH, Choudhary S, Hoffman P, Hartman A, Srivastava A, Molla G, Madad S, Fernandez-Granda C, Satija R: Dictionary learning for integrative, multimodal and scalable single-cell analysis. Nat Biotechnol 2024, 42:293–304.

