## Supplementary Data for "Microglial lipid droplet accumulation mediated by ACSL1 is DRP1-dependent"

*Correspondence: Kim Tieu (Ktieu@mailbox.sc.edu).

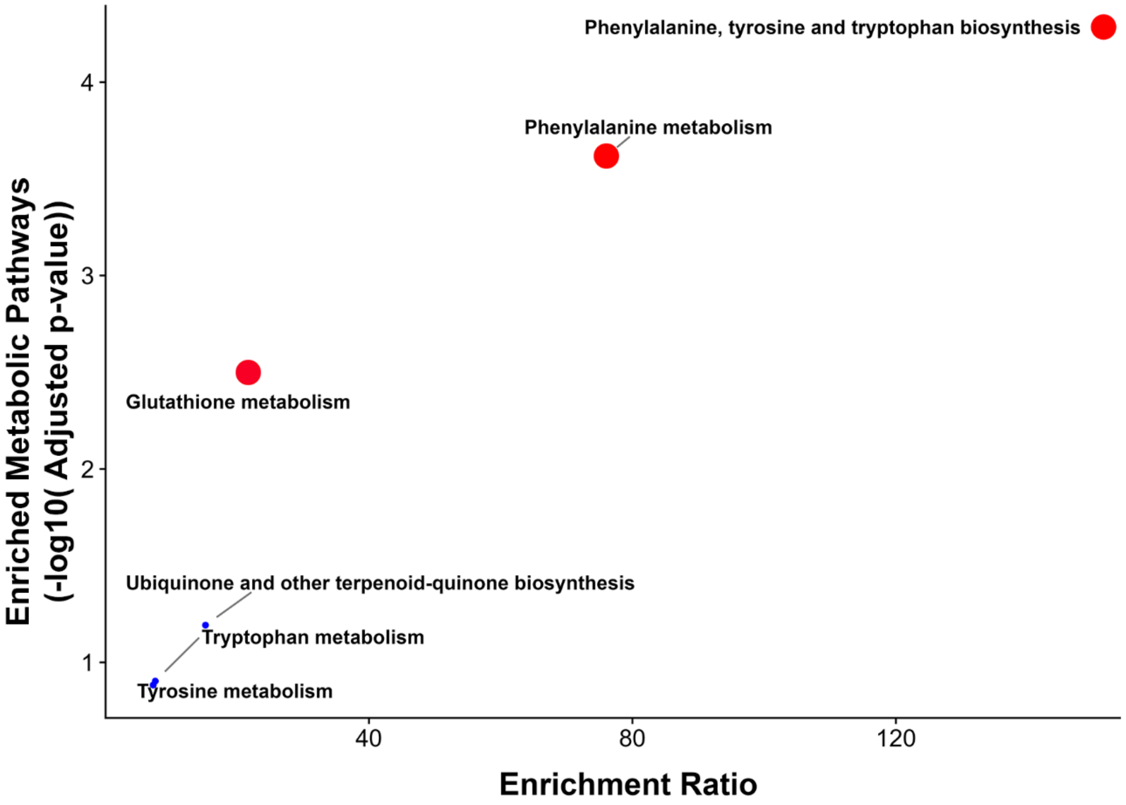


**Supplementary Fig. 1 | Age-associated metabolic pathway enrichment in the ventral midbrain.** Bubble plot showing pathways enriched among metabolites that differed with age. Ventral midbrain samples from young (3–4 months) and aged (18–24 months) $Dnm1l^{+/+}$ and $Dnm1l^{+/-}$ mice were analyzed by untargeted metabolomics. Metabolite abundance was assessed by two-way analysis of variance (ANOVA), with age and genotype as factors. n = 40 mice (5 females and 5 males per age–genotype group).

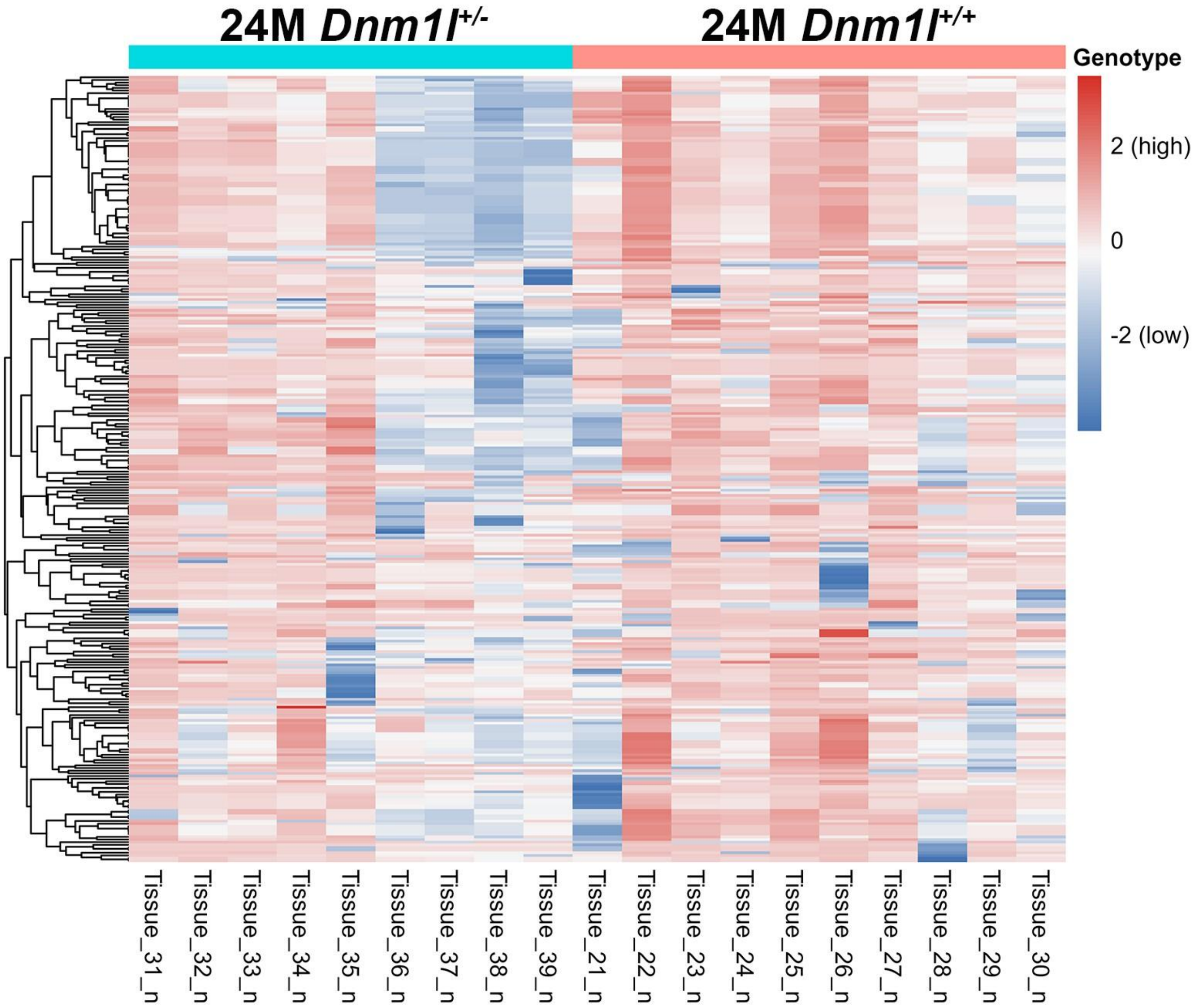


**Supplementary Fig. 2 | Age-associated changes in ventral midbrain glycerophospholipids.** Heat map showing glycerophospholipid species in the ventral midbrain 18–24 months old *Dnm1l*$^{+/+}$ and *Dnm1l*$^{+/-}$ mice. Lipid species were quantified by untargeted lipidomics and analysed by two-way ANOVA, with age and genotype as factors. n = 19 mice (4-5 females and 4-5 males per age–genotype group).

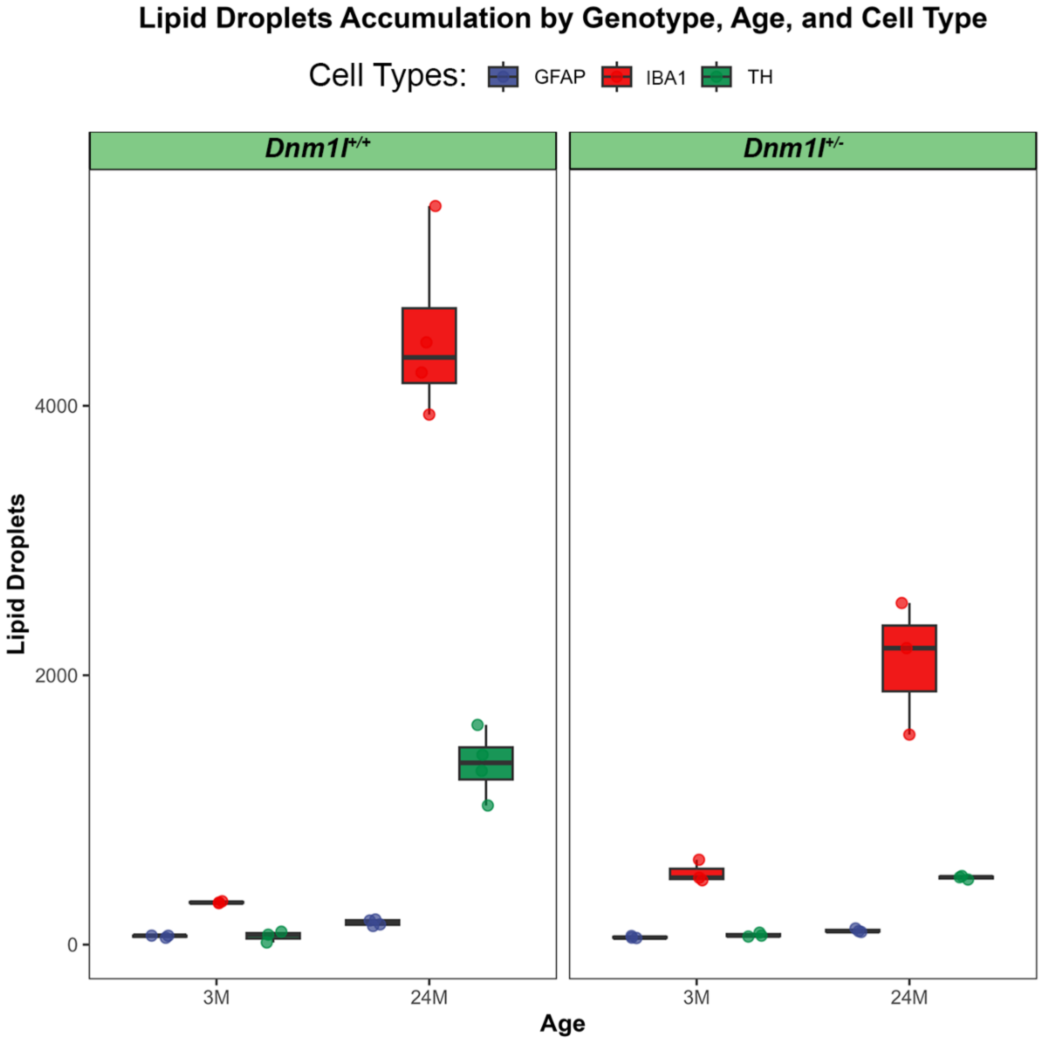


**Supplementary Fig. 3 | Age- and genotype-associated lipid-droplet burden across brain cell types.** Perilipin-2-positive lipid droplets were quantified in microglia, dopaminergic neurons, and astrocytes from young (3–4 months) and aged (18–24 months) $Dnm1l^{+/+}$ and $Dnm1l^{+/-}$ mice using Imaris. The box plot shows the mean number of lipid droplets per cell, stratified by age and genotype and color-coded by cell type.

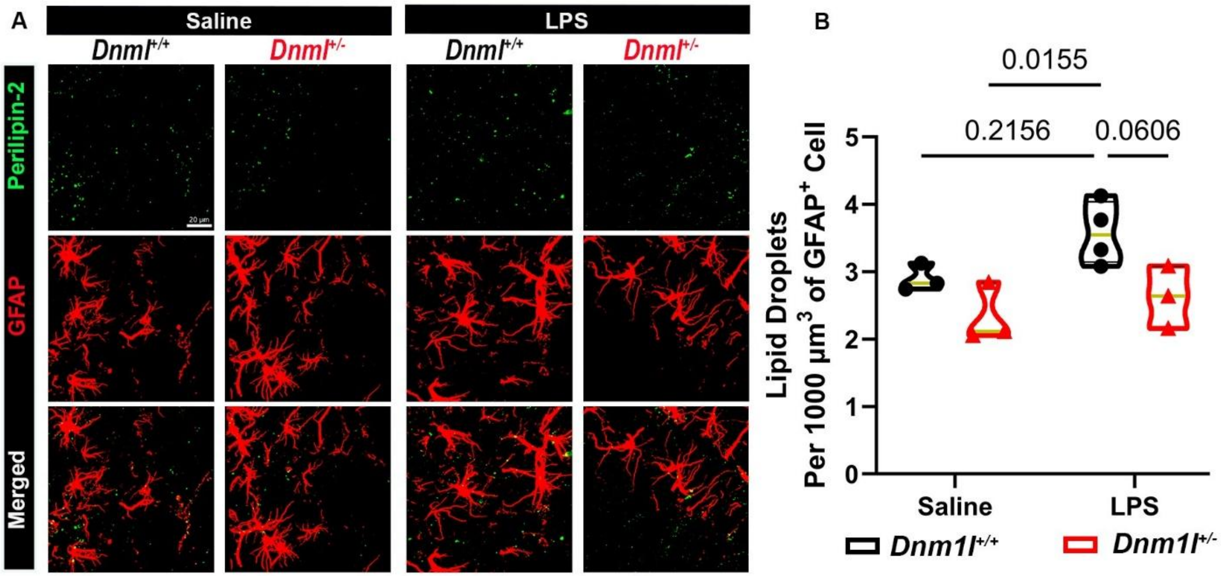



**Supplementary Fig. 4 | LPS induces modest lipid-droplet accumulation in astrocytes.** Three-month-old *Dnm1l*$^{+/+}$ and *Dnm1l*$^{+/-}$ mice received LPS (1 mg/kg/day) for 4 days, after which brains were collected for histological analysis. **(A)** Representative immunofluorescence images of perilipin-2-positive lipid droplets in GFAP-positive astrocytes. **(B)** Lipid droplets were quantified using Imaris. For each animal, the number of lipid droplets associated with GFAP-positive cells was normalized to GFAP-positive volume and averaged to obtain an animal-level value; data are shown by genotype and treatment.

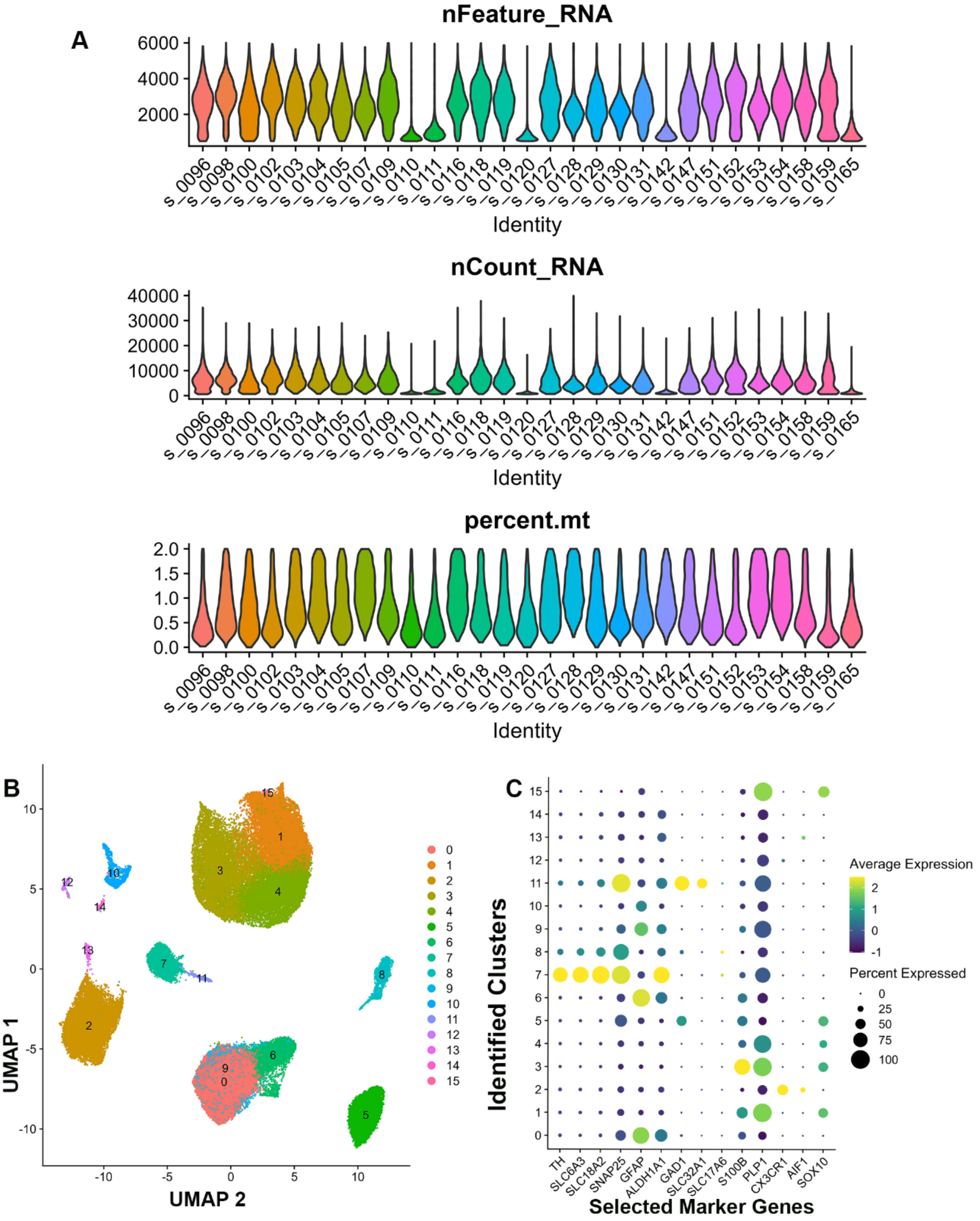


**Supplementary Fig. 5 | Quality control, clustering and annotation of the single-nucleus RNA-sequencing dataset.** (**A**), Quality-control metrics for 77,816 nuclei retained from post-mortem brain samples from 15 donors with PD and 14 donors without PD. Nuclei with <500 detected features, >6000 detected features, or >2% mitochondrial transcripts were excluded. **(B)** Uniform manifold approximation and projection (UMAP) of the quality-controlled, normalized, and integrated dataset after unsupervised clustering. Each point represents one nucleus, and colors denote transcriptionally distinct clusters (0–15); distances reflect similarity in global gene-expression profiles. (**C**) Dot plot of marker-gene expression used for cluster annotation. Color indicates average expression, and dot size indicates the percentage of nuclei in each cluster expressing the indicated marker.

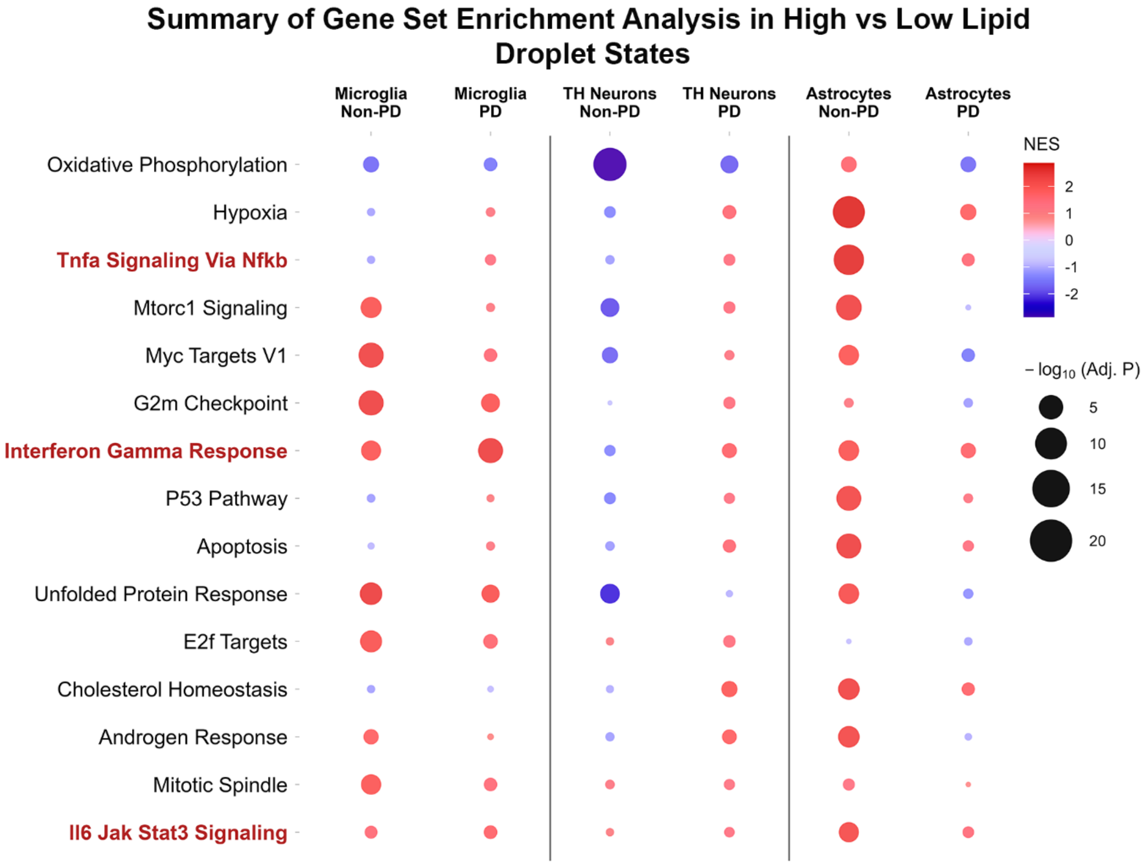



**Supplementary Fig. 6 | Lipid-droplet-high states are associated with NF-κB-related pathways in microglia and dopaminergic neurons.** Bubble plots showing hallmark gene sets enriched between lipid-droplet (LD)-high and LD-low nuclei, stratified by cell type and disease status. A composite LD score was calculated for each nucleus from the expression of established LD-biogenesis genes; nuclei in the top and bottom quartiles were classified as LD-high and LD-low, respectively. Differential gene-expression and gene-set enrichment analyses were performed separately for microglia, dopaminergic neurons, and astrocytes from donors with or without PD. Color indicates the normalized enrichment score (NES; positive, enrichment in LD-high nuclei; negative, enrichment in LD-low nuclei), and dot size indicates family-wise error rate-adjusted significance.

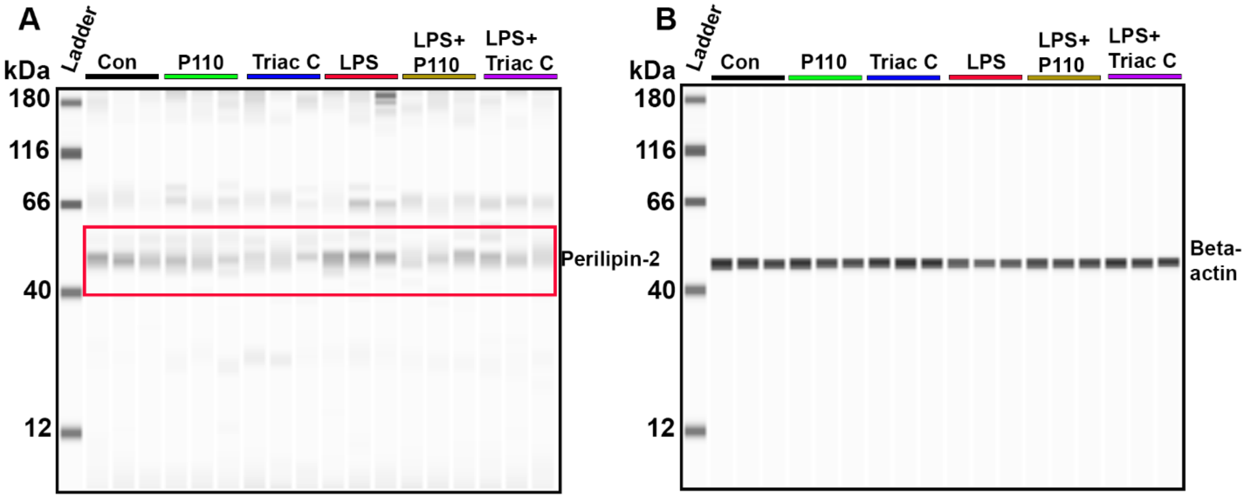


**Supplementary Fig.7 | Uncropped Capillary Electrophoresis Blots for Perilipin-2 in LPS-Treated Primary Microglia Samples.** Primary microglia samples from wild-type mice were treated with LPS (100ng/mL) for 24 hours in the presence or absence of P110 or Triacsin C, and samples were collected for immunoblotting. (A) Perilipin-2 blot in LPS-treated primary microglia. (B) Beta-actin blot in LPS-treated primary microglia (used for normalization).

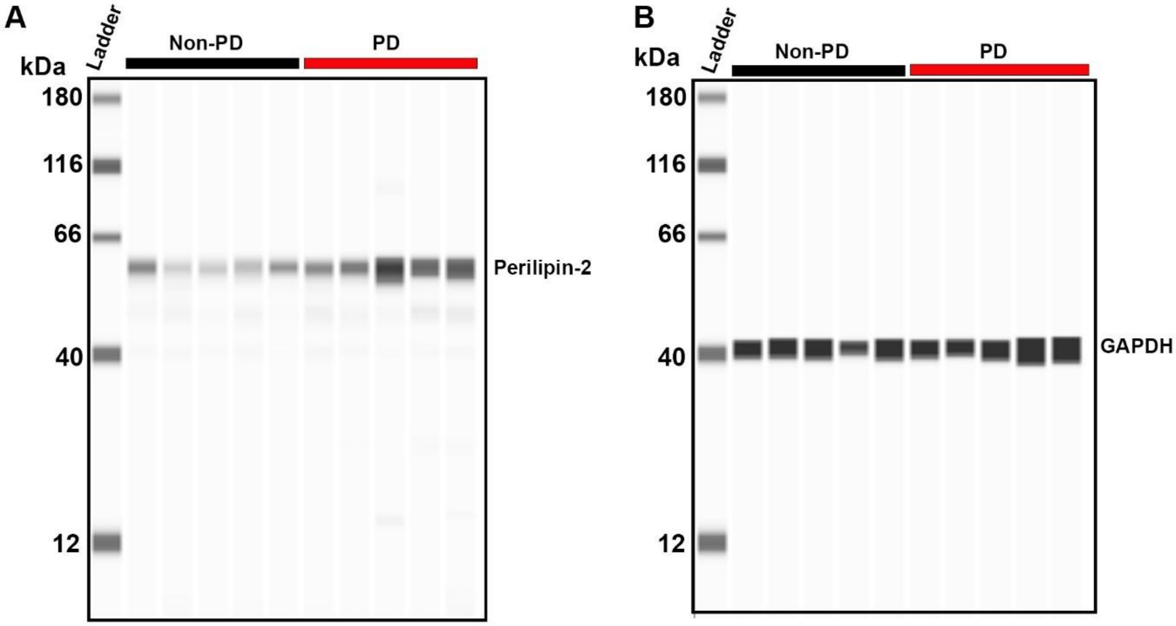


**Supplementary Fig.8 | Uncropped Capillary Electrophoresis Blots for Perilipin-2 in Human PD and Non-PD Samples.** Human brain SNpc samples from PD and non-PD age-matched controls were fractionated into cytoplasmic and nuclear fractions, and Perilipin-2 was assessed by immunoblotting in the cytoplasmic fraction. (A) Perilipin-2 blot for PD and non-PD age-matched controls. (B) GAPDH blot for PD and non-PD age-matched controls (used for normalization).

### Supplementary Tables and Data.

1. **Supplementary Table 1. Metabolites ANOVA Result**
2. **Supplementary Table 2. Lipidomics ANOVA Result**
3. **Supplementary Table 3. Human Samples for Protein-RNA-IF**
4. **Supplementary Table 4. Demographic Characteristics of Human Samples**
5. **Supplementary Data 1. Metabolite Abundance (Raw Data)**
6. **Supplementary Data 2. Lipid Abundance (Raw Data)**
